# WolSEP: A modular genetic platform for scalable *Wolbachia*-based insect population suppression

**DOI:** 10.64898/2026.11.30.770217

**Authors:** Fangying Chen, Charlotte Chang, Igor Antoshechkin, Junru Liu, Zhiyong Xi, Omar S. Akbari

## Abstract

The geographic expansion of *Anopheles stephensi*, an invasive urban malaria vector, presents a growing challenge to malaria control. *Wolbachia*-based incompatible insect technique (IIT) offers a promising approach for population suppression but requires scalable production of incompatible males while reliably excluding females. Here, we introduce WolSEP, a modular platform integrating *Wolbachia*-induced cytoplasmic incompatibility with genetically stable, fluorescence-based sex separation in *An. stephensi*. By combining a *Wolbachia*-infected strain with dual-color SEPARATOR, we generated mosquitoes in which males exhibit both green and red fluorescence, whereas females exhibit only red fluorescence, enabling sex discrimination from the first larval instar. Unlike conventional genetic sexing systems dependent on sex-chromosome linkage, SEPARATOR exploits sex-specific alternative splicing, avoiding recombination-mediated breakdown of marker–sex associations. The parental SEPARATOR line maintained accurate sex discrimination across more than 30 generations, demonstrating long-term phenotypic stability. WolSEP males retained reproductive functionality despite reduced longevity, inducing near-complete cytoplasmic incompatibility and substantially reducing egg hatch when competing with wild-type males. Automated fluorescence-based sorting recovered 4,518 larvae with the expected male-specific fluorescence at rates reaching 285 males per minute, with no females detected among the resulting pupae examined by morphological sexing. Together, these findings demonstrate the feasibility of combining stable genetic sex separation, automated male production, and *Wolbachia*-mediated reproductive incompatibility in a unified platform. The recombination-independent architecture and multigenerational stability demonstrated in the parental SEPARATOR line provide important advantages for reliable mass rearing, while WolSEP offers a potentially adaptable framework for scalable IIT-based suppression across insect species.

## Introduction

Malaria remains a major global health challenge, driven by persistent transmission, increasing drug resistance, and limitations of existing interventions [1]. The emergence and rapid spread of *Anopheles stephensi*, an invasive urban malaria vector, poses an additional threat to malaria control efforts. Native to South Asia and the Middle East, *An. stephensi* has expanded into the Horn of Africa, with established populations reported in Djibouti, Ethiopia, Sudan, and Somalia [2,3]. Unlike many major African malaria vectors, *An. stephensi* is well adapted to urban environments, breeding in artificial water containers and thriving in densely populated settings. Its ecological flexibility and increasing resistance to commonly used insecticides further challenge conventional interventions, including indoor residual spraying and insecticide-treated bed nets [4]. These challenges underscore the need for complementary, scalable, and species-targeted approaches to mosquito population suppression.

One promising strategy is the *Wolbachia*-based incompatible insect technique (IIT), which exploits cytoplasmic incompatibility (CI) to suppress mosquito populations [5–7]. When males carrying an incompatible *Wolbachia* infection mate with females lacking a compatible infection, CI causes embryonic lethality, reducing reproductive output and enabling population suppression through repeated male-only releases [6,8,9]. Unlike self-sustaining genetic interventions, IIT requires continued production and release of incompatible males, providing an operational means of controlling the intensity and duration of suppression [10]. Large-scale deployments combining IIT with low-dose irradiation as an additional safeguard to sterilize inadvertently released females have demonstrated sustained mosquito suppression, including reductions exceeding 90% in wild-type female *Ae. aegypti* abundance following prolonged releases in Singapore [11], with subsequent evaluations also demonstrating reductions in dengue incidence [12]. Although CI-inducing *Wolbachia* infections are not naturally established in *Anopheles*, stable transinfected *An. stephensi* lines carrying wAlbB or wPip have been generated and exhibit robust maternal transmission and strong CI, characterized by near-complete suppression of egg hatch in crosses between infected males and uninfected females [13,14]. These advances provide a foundation for extending *Wolbachia*-based IIT to malaria vectors, but practical implementation requires overcoming important challenges in male production and sex separation.

A central challenge for *Wolbachia*-based IIT is producing large numbers of males while preventing the accidental release of infected females. Because *Wolbachia* is maternally inherited, released females carrying the same infection as the incompatible males could transmit the bacterium to subsequent generations, potentially establishing the infection in the target population and undermining suppression [6,15]. Population-dynamics modelling has evaluated the risk of such establishments following accidental female releases, highlighting the need for stringent female-exclusion standards and complementary safeguards during IIT deployment [16]. Consequently, effective IIT requires accurate, scalable, and verifiable sex separation. Conventional mosquito sex-sorting methods often exploit sexual size dimorphism at the pupal stage, but their reliability varies among species [17]. In *Anopheles*, overlapping male and female pupal sizes complicate mechanical separation [10,18]. Moreover, pupal-stage sorting requires rearing both sexes through most of development, increasing demands on space, food, water, and handling. Genetic sex separation at early larval stages could reduce these requirements by enabling females to be removed shortly after hatching [19].

Earlier transgenic sexing approaches in *An. stephensi* employed the male-specific β2-tubulin promoter to drive enhanced green fluorescent protein (EGFP) expression in the testes, enabling identification and automated separation of males from females beginning at the third larval instar [20]. Although this approach established an important precedent for fluorescence-based sex sorting, its reliance on tissue-specific promoter activity restricted fluorescence to the developing testes. The Sexing Element Produced by Alternative RNA-splicing of a Transgenic Observable Reporter (SEPARATOR) system offers an alternative by combining broadly active promoters with sex-specific alternative splicing to generate readily detectable, whole-body fluorescent phenotypes rather than fluorescence confined to specific tissues. This enables early identification and automated separation of males and females without requiring detection of localized reproductive structures. SEPARATOR has been developed across multiple insect species, demonstrating its potential portability [21–25]. Unlike conventional genetic sexing systems that depend on sex-chromosome linkage or chromosomal rearrangements, SEPARATOR achieves sex discrimination through regulated alternative splicing, independent of transgene chromosomal location [22,26]. This architecture avoids reliance on sex-linked inheritance and the associated risk of recombination-mediated breakdown of sexing accuracy, potentially improving genetic stability during long-term colony maintenance and mass rearing [17,22,26–29].

Despite these advances, integrating genetic sex separation with *Wolbachia*-based IIT into a scalable male-production platform remains an important technological challenge. The original SEPARATOR system developed in *An. stephensi* relied on a single male-specific fluorescent marker, leaving transgenic females indistinguishable from nontransgenic individuals [22]. Incorporating an additional constitutively expressed fluorescent marker could overcome this limitation by providing two complementary functions: sex-specific fluorescence enables male–female discrimination, whereas constitutive fluorescence independently identifies transgene-bearing individuals of both sexes. Such a dual-color architecture could facilitate colony maintenance, quality control, and automated sorting during mass production while enabling detection and surveillance of transgenic individuals in laboratory, semi-field, and field settings, including inadvertently released females. However, despite independent advances in genetic sex separation and *Wolbachia*-based reproductive incompatibility, a unified platform combining early developmental sex discrimination, automated male sorting, and strong CI has yet to be demonstrated in *An. stephensi*. Establishing such a platform would address a critical technological barrier to scalable, high-fidelity male production for IIT.

Here, we address this gap through the development of WolSEP (*Wolbachia*–SEPARATOR), an integrated platform combining dual-color genetic sex separation, automated fluorescence-based sorting, and *Wolbachia*-mediated reproductive incompatibility in *An. stephensi*. We established WolSEP by integrating a dual-color SEPARATOR system with a wPip-infected strain (**Fig. 1A**), bringing together two mechanistically distinct components: a robust genetic system enabling early identification and separation of males and females, and a *Wolbachia* infection that renders males reproductively incompatible with uninfected target females. The resulting WolSEP line enables robust sex discrimination from the first larval instar, with males expressing both EGFP and the red fluorescent protein DsRed and females expressing DsRed alone, allowing independent identification of transgene-bearing individuals of both sexes. We demonstrate that WolSEP males induce strong cytoplasmic incompatibility, suppress egg hatch in mating-competition assays, and can be separated using automated fluorescence-based sorting. By combining early genetic sex discrimination with automated sorting, WolSEP addresses the requirement for high-fidelity male-only production central to the effectiveness and biosafety of *Wolbachia*-based IIT. Together, these findings establish the feasibility of integrating genetic sex separation, automated male production, and *Wolbachia*-induced reproductive incompatibility into a unified IIT platform. Because these components operate through independent molecular mechanisms, WolSEP provides a modular framework for potential adaptation to other mosquito vectors and insect species through the incorporation of suitable sex-specific regulatory elements and compatible CI-inducing *Wolbachia* infections, subject to species-specific development and validation.

**Figure 1.**
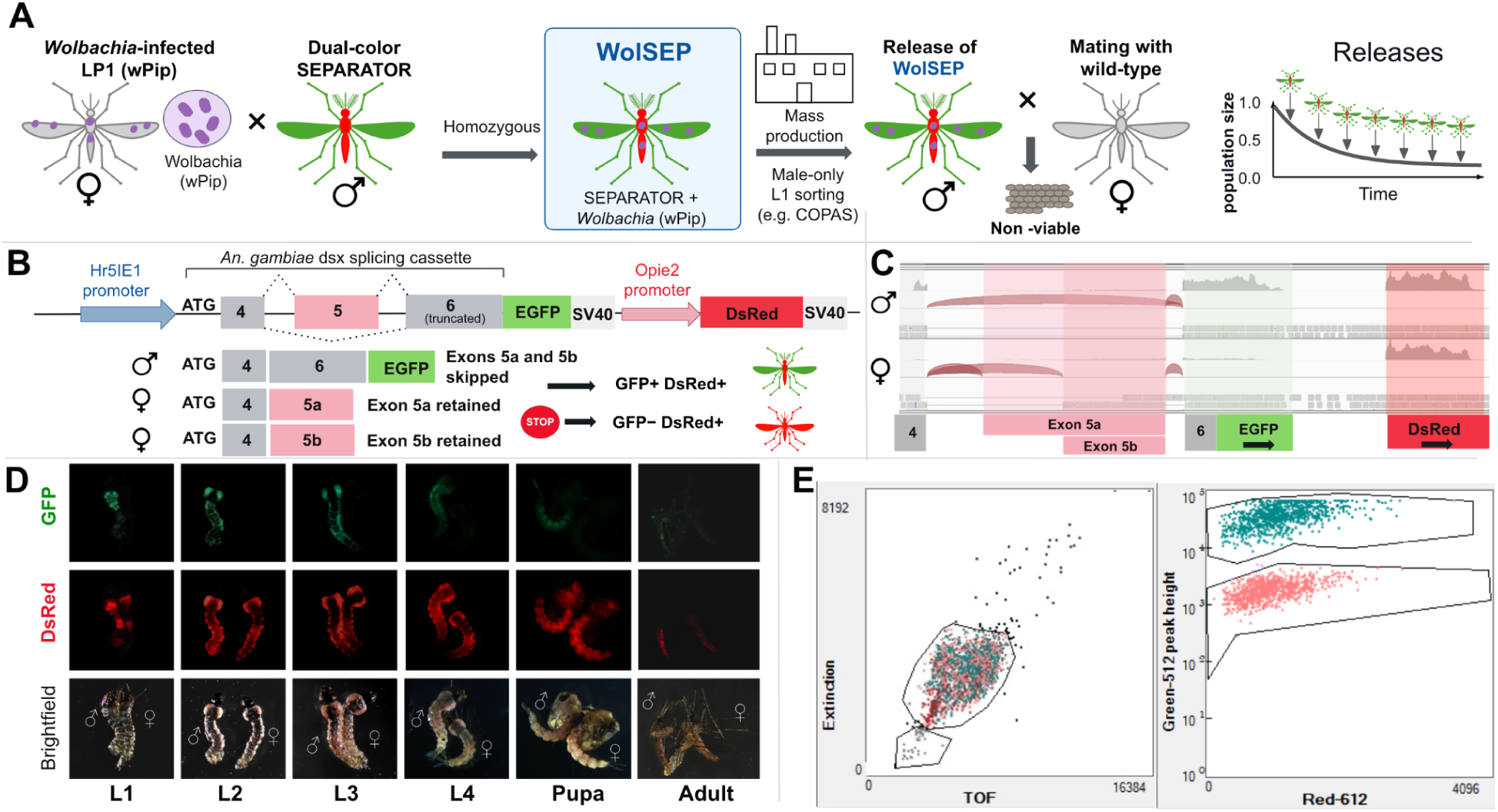
Design, molecular validation, and automated sex sorting of WolSEP in *Anopheles stephensi*. **(A)** Schematic of the WolSEP strategy. Females from the *Wolbachia* wPip-infected LP1 line were crossed with males from the dual-color SEPARATOR line AL1016, followed by backcrossing and selection to establish WolSEP (AL1020), which carries both the SEPARATOR transgene and *Wolbachia* (wPip). Following mass production, automated fluorescence-based sorting enables the recovery of WolSEP males for release. Mating between WolSEP males and wild-type (WT) females induces cytoplasmic incompatibility (CI), resulting in embryonic lethality. Repeated releases of incompatible males are expected to suppress the target population. **(B)** Architecture and sex-specific alternative splicing of the dual-color SEPARATOR construct. The cassette contains a modified *An. gambiae doublesex* (*dsx*) splicing module comprising truncated exons 4 and 6, an intact exon 5 with two alternative forms (5a and 5b), and the two complete introns flanking exon 5, inserted within the EGFP coding sequence under the control of the Hr5IE1 promoter. In males, exon 5 is predominantly skipped, joining exons 4 and 6 and restoring functional EGFP expression. In females, exon 5a or 5b is retained, introducing a premature stop codon that prevents functional EGFP expression. A constitutively expressed DsRed marker driven by the Opie2 promoter identifies transgenic individuals of both sexes, producing distinct GFP⁺DsRed⁺ male and GFP⁻DsRed⁺ female phenotypes. **(C)** RNA-seq read coverage and splice-junction analysis across the engineered SEPARATOR cassette in WolSEP males and females. Male transcripts predominantly exhibit direct splicing between exons 4 and 6, whereas female transcripts predominantly include exon 5a or 5b. Both female-associated splice variants are supported by RNA-seq junction reads, demonstrating alternative exon 5 usage. Although low levels of female-associated splice junctions are also detected in males, the strong enrichment of exon 4–6 junctions in males and exon 5-containing junctions in females demonstrates robust sex-biased alternative splicing. **(D)** Representative GFP fluorescence, DsRed fluorescence, and brightfield images of WolSEP males and females across developmental stages, including first- through fourth-instar larvae (L1–L4), pupae, and adults. Male-specific GFP expression and constitutive DsRed expression enable fluorescent sex discrimination beginning at L1 and continuing throughout development. **(E)** COPAS gating strategy for automated fluorescence-based sorting of first-instar WolSEP larvae. Events were initially gated using time of flight (TOF) and extinction to distinguish mosquito material from debris, followed by exclusion of embryos based on Red-612 fluorescence and extinction peak height. The remaining larval events were classified using Green-512 and Red-612 fluorescence, distinguishing GFP⁺DsRed⁺ males from GFP⁻DsRed⁺ females. GFP⁺DsRed⁺ events were selected for automated collection.

## Results

### Engineering a dual-color SEPARATOR

We engineered a dual-color SEPARATOR system for fluorescence-based sex identification in *An. stephensi*. The construct incorporates a modified *Anopheles gambiae doublesex* (*AngDsx*) sex-specific splicing cassette within the EGFP coding sequence under the control of the Hr5IE1 promoter, with a 3′ p10 regulatory element. The cassette includes truncated *An. gambiae dsx* exons 4 and 6 and contains the full-length exon 5 and its two flanking introns, preserving the native sex-specific splicing elements. The cassette generates sex-specific transcript isoforms: in females, exon 5 is retained, introducing a premature stop codon that prevents functional EGFP expression, whereas in males, exon 5 is skipped and exon 4 is spliced directly to exon 6, producing functional EGFP. A constitutively expressed DsRed marker driven by the Opie2 promoter was included to mark transgenic individuals of both sexes (**Fig. 1B,C**). Thus, males are GFP⁺DsRed⁺, whereas females are GFP⁻DsRed⁺, providing distinct fluorescent signatures for both sexes.

Two independent transgenic lines, 1016 and 1016b, derived from separate transformation events, were generated and outcrossed to wild-type mosquitoes for four generations. Both lines exhibited constitutive DsRed fluorescence in males and females and male-specific GFP fluorescence. Line 1016 was selected for further characterization because of its stronger fluorescence intensity. Long-term fluorescence stability was therefore evaluated only in AL1016. DsRed fluorescence was readily detectable in both sexes from the first-instar (L1) larval stage through pupation, while male-specific GFP fluorescence was detectable from L1 onward (**Fig. 1D**). Fluorescence-based sex assignments made during larval development were confirmed by morphological sexing at the pupal stage. Line 1016 showed complete concordance between fluorescence-based and morphological sex during initial characterization at G2–G4 (n = 598) and during long-term colony maintenance at G26, G30, and G31 (n = 3,192; **Table S1**). This concordance persisted across >30 generations, demonstrating stable inheritance and maintenance of the sex-specific fluorescent phenotype. Together, these results establish the dual-color SEPARATOR as a genetically stable system for reliable sex discrimination from the earliest larval stage.

### Generation of the WolSEP line by genetic crossing

To establish WolSEP, *Wolbachia*-infected LP1 females were crossed with males from the dual-color SEPARATOR line AL1016. Among 30 SEPARATOR-positive F1 females isolated for oviposition, 15 laid eggs and 11 produced viable broods, all of which retained the SEPARATOR construct. *Wolbachia* infection was detected in 8 of the 11 viable broods (**Table S2**). The developing line was backcrossed to AL1016 through F3 while maintaining selection for both the SEPARATOR transgene and *Wolbachia* infection. Following backcrossing, the line was maintained for two additional generations, with continued screening for *Wolbachia* infection. At F4, 15 of 16 recovered broods were *Wolbachia*-positive, and by F5, all 26 recovered broods were *Wolbachia*-positive (**Table S2**). Beginning at F6, selection focused on establishing a WolSEP line (AL1020) homozygous for SEPARATOR while retaining *Wolbachia*. Although fully fluorescent broods were recovered at F6, they did not produce viable offspring, necessitating continued propagation from SEPARATOR-positive individuals from partially fluorescent broods. At F8, 10 fully fluorescent families were recovered and used to establish iso-female broods at F9. Three of these families produced exclusively fluorescent progeny at F9, and one continued to produce exclusively fluorescent progeny at F10 (**Table S2**). This stable dual-color SEPARATOR, *Wolbachia*-infected line was designated WolSEP and used for all subsequent experiments.

### Nanopore sequencing confirms SEPARATOR integration and wPip infection in WolSEP

Following establishment of the WolSEP line, we used Nanopore whole-genome sequencing to characterize the SEPARATOR insertion and confirm the presence of *Wolbachia*. After demultiplexing, the WolSEP dataset comprised 1,795,140 reads totaling 1.67 Gb, with a read N50 of 2.35 kb. *De novo* assembly using Flye generated a 91.8-Mb assembly with an N50 of 18.3 kb. Alignment of the SEPARATOR 1184S4 vector sequence to the assembly identified a single transgene-containing contig. Sequences flanking the *piggyBac* insertion mapped concordantly to a single locus within an intron of *groucho* (LOC118504642) on chromosome 2 (NC_050202.1:71373239–71373244), independently confirming the insertion site previously identified by inverse PCR (**Fig. S1**).

Alignment of raw Nanopore reads to the insertion locus further supported the expected *piggyBac* integration, with multiple reads terminating at the TTAA insertion site and no wild-type reads spanning the locus. The absence of wild-type reads was consistent with homozygosity, although the low autosomal sequencing depth (approximately 4×) limits the strength of this evidence (**Fig. S1**). Alignment of both raw reads and the transgene-containing assembled contig to 1184S4 showed coverage across the transgene and the expected 5′ and 3′ *piggyBac* boundaries, with no apparent large-scale structural abnormalities. The mean sequencing depth of the SEPARATOR sequence was 5.36×, corresponding to 1.33-fold the mean autosomal sequencing depth (4.03×; **Table S3**).

Whole-genome sequencing also confirmed abundant wPip genomic DNA in WolSEP. Mean sequencing depth across the wPip genome was 294.52×, substantially exceeding the 3.08–4.04× coverage of the host chromosomes (**Table S3**). Reads were broadly distributed across the wPip genome, with most regions exhibiting approximately 250× coverage and several localized regions exceeding 1,000×, likely corresponding to repetitive sequences (**Fig. S2**). Normalization of wPip sequencing depth to the mean autosomal sequencing depth (4.03×), yielded an estimated ratio of approximately 73 wPip genome equivalents per haploid host genome, or approximately 146 wPip genome equivalents per diploid host genome (**Table S3**). These sequencing-depth estimates indicate high relative wPip abundance in the WolSEP sample but should not be interpreted as a direct measurement of bacterial cells per host cell. Together, these genomic analyses support the expected genomic integration and structural integrity of the SEPARATOR construct and demonstrate extensive genome-wide representation of wPip in the established WolSEP line.

### RNA-seq confirms sex-biased SEPARATOR splicing and preserved *groucho* expression

To characterize SEPARATOR splicing and determine whether transgene integration affected expression of the gene containing the insertion site, we performed RNA sequencing of male and female WolSEP and LP1 mosquitoes, generating 12 libraries in total (**Table S4a**). Libraries yielded an average of approximately 20 million paired-end reads per sample, with ∼95% of reads aligning to the *An. stephensi* reference genome and ∼89% mapping uniquely (**Table S4b**). Sample clustering and principal component analysis identified no apparent outliers among the 12 libraries (**Fig. S3**).

Junction-read analysis revealed strongly sex-biased alternative splicing of the SEPARATOR cassette. In males, the predominant splice junction connected a truncated exon 4 directly to a truncated exon 6, corresponding to the expected male-specific transcript, whereas in females, exon 5-containing transcripts predominated, consistent with inclusion of the female-specific exon (**Fig. 1C**). Male-specific exon 4–6 junctions accounted for <0.52% of SEPARATOR junction reads in females, whereas female-associated exon 5–6 junctions accounted for 15.8–18.7% of junction reads in males (**Table S4c**). Thus, although SEPARATOR splicing was not completely sex-specific at the transcript level, the strong enrichment of exon 4–6 junctions in males and their near absence in females demonstrate robust sex-biased processing of the engineered *dsx* cassette. By comparison, endogenous *dsx* exhibited more stringent sex-specific splicing, with only a single exon 5–6 junction read detected in males (**Table S4d**). Comparison with LP1 revealed similar endogenous *dsx* splice-junction patterns in WolSEP, with no apparent alteration in sex-specific splicing (**Fig. S4, Table S4d**).

Because Nanopore sequencing localized the SEPARATOR insertion to an intron of *groucho* (LOC118504642), we next examined whether transgene integration was associated with altered *groucho* expression. No significant difference in *groucho* transcript abundance was detected between WolSEP and LP1 in either females (log2 fold change = 0.14, 95% CI: −0.039 to 0.327, adjusted *P* = 0.299) or males (log2 fold change = 0.18, 95% CI: 0.019 to 0.338, adjusted *P* = 0.066; **Table S4e**). These results indicate that the SEPARATOR insertion within the *groucho* intron was not associated with a detectable change in overall *groucho* transcript abundance.

Genome-wide differential expression analysis identified substantial transcriptional differences between WolSEP and LP1 in both sexes. Detailed analyses of differential gene expression, sex-biased expression, sex × genotype interactions, and GO enrichment are presented in the Supplementary Results (**Fig. S5, Tables S5–S15**). Endogenous *dsx* (LOC118506880) showed no significant sex × genotype interaction (adjusted *P* = 0.126), suggesting that the effect of genotype (WolSEP versus LP1) on *dsx* expression did not differ significantly between males and females. Because WolSEP and LP1 differ in genetic background as well as the presence of the SEPARATOR transgene, these genome-wide expression differences and sex × genotype interactions cannot be attributed specifically to SEPARATOR integration.

### WolSEP males induce strong cytoplasmic incompatibility

To determine whether WolSEP males retained the ability to induce *Wolbachia*-mediated cytoplasmic incompatibility (CI), WolSEP males were crossed with wild-type females alongside reciprocal and control crosses (**Fig. 2A; Table S16a**). Egg morphology was consistent with *Wolbachia*-induced CI. Eggs from the incompatible WolSEP ♂ × wild-type ♀ cross remained uniformly brownish, whereas eggs from compatible crosses darkened and underwent normal embryonic development (**Fig. 2B**). Although females produced eggs in all replicates, none of the 1,143 eggs from the incompatible cross hatched, corresponding to 0% egg hatch. In contrast, reciprocal and control crosses—wild-type ♂ × WolSEP ♀, WolSEP ♂ × WolSEP ♀, and wild-type ♂ × wild-type ♀—produced viable offspring, with observed hatch rates ranging from 48% to 72% (**Fig. 2C**). Hatch rates differed significantly among the four crosses (quasibinomial GLM, *F*3,6= 82.06, *P* < 0.001). Pairwise comparisons showed significantly lower hatch rates in the WolSEP ♂ × wild-type ♀ cross than in each of the three compatible crosses (mean reductions of 50.8–65.5 percentage points; adjusted *P* ≤ 0.0364; **Table S16b**), whereas no significant differences were detected among the compatible crosses (all adjusted *P* > 0.05; **Table S16b**). Together, these results demonstrate that WolSEP males retain strong *Wolbachia*-induced CI, resulting in complete suppression of egg hatch in the primary CI assay. In a separate reproductive-performance assay, however, 11 of 1,778 eggs hatched (0.6%; **Table S17e**), and the resulting larvae exhibited the SEPARATOR fluorescence marker, indicating that low-level residual hatch can occur despite the strong incompatibility phenotype.

**Figure 2.**
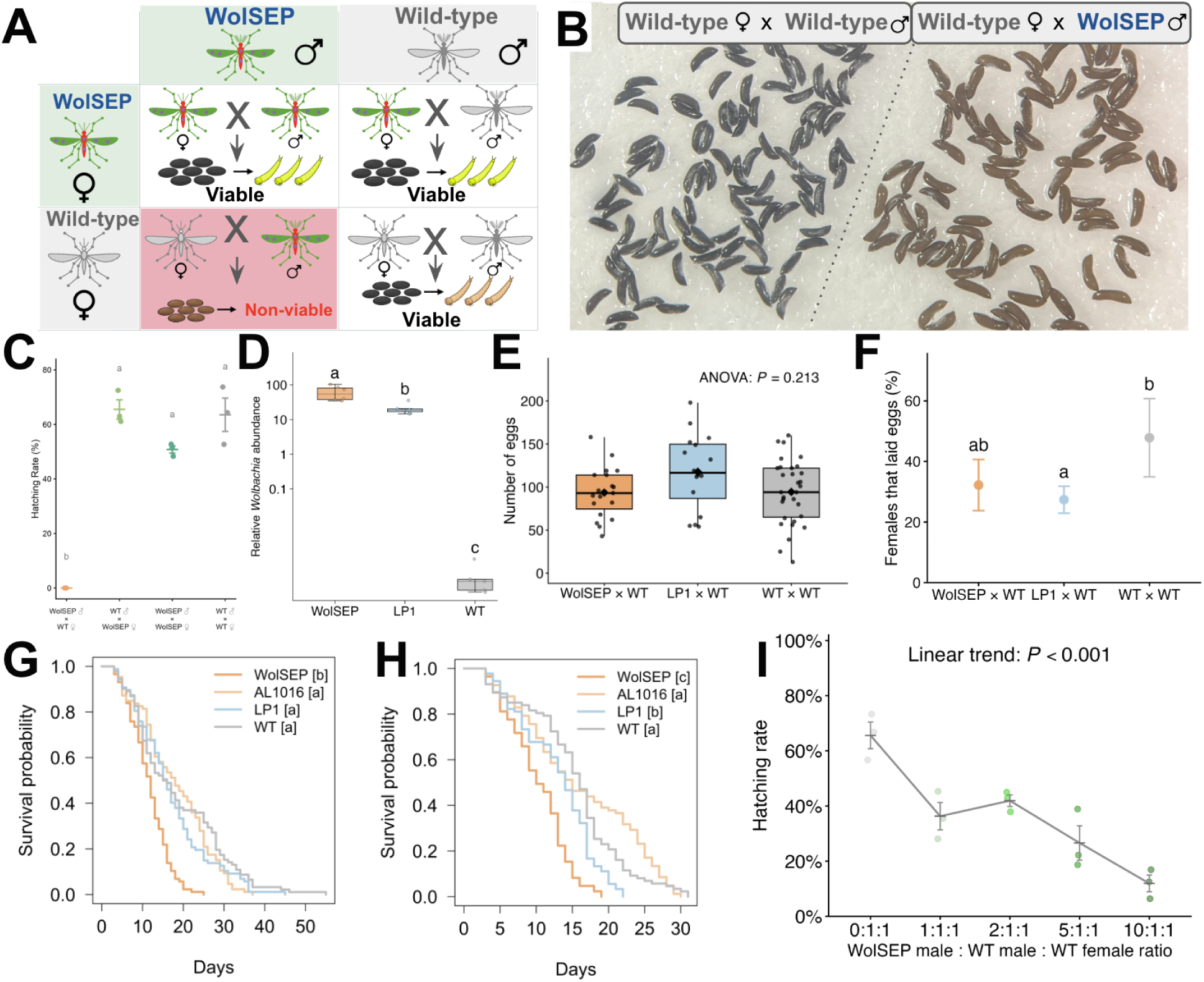
Cytoplasmic incompatibility, reproductive performance, survival, and mating competitiveness of WolSEP males. **(A)** Schematic illustrating reciprocal crosses between WolSEP and wild-type (WT) mosquitoes and their reproductive outcomes. Crosses between WolSEP males and WT females induce *Wolbachia*-mediated cytoplasmic incompatibility (CI), resulting in embryonic lethality and nonviable eggs, whereas reciprocal and compatible control crosses produce viable offspring. **(B)** Representative eggs from compatible WT female × WT male crosses (left) and incompatible WT female × WolSEP male crosses (right). Eggs from compatible crosses darken during embryonic development, whereas eggs from incompatible crosses remain brownish, consistent with *Wolbachia*-induced CI. **(C)** Egg hatch rates from reciprocal crosses between WolSEP and WT mosquitoes. Points represent biological replicates, and error bars indicate mean ± SD. Different letters indicate statistically significant differences among crosses based on replicate-paired t-tests with Holm-adjusted P-values (adjusted P < 0.05). **(D)** Relative *Wolbachia* abundance in WolSEP, LP1, and WT males measured by quantitative PCR (qPCR) targeting *BamA* and normalized to the host *rps6* gene. Values are displayed on a logarithmic scale. Different letters indicate statistically significant differences among lines (Tukey’s HSD, adjusted *P* < 0.05). **(E–F)** Reproductive performance of WolSEP, LP1, and WT males crossed with WT females. **(E)** Number of eggs laid per ovipositing female. No significant differences were detected among groups (ANOVA, *P* = 0.213). **(F)** Proportion of wild-type females that oviposited following exposure to WolSEP, LP1, or wild-type males. Oviposition was used as an indirect indicator of reproductive performance rather than a direct measure of mating success. Different letters indicate statistically significant differences among groups (Tukey-adjusted pairwise comparisons, *P* < 0.05). **(G–H)** Kaplan–Meier survival curves comparing WolSEP, SEPARATOR-only (AL1016), LP1, and WT males under **(G)** virgin and **(H)** mated conditions. Letters in square brackets indicate statistical groupings based on pairwise log-rank tests with Benjamini–Hochberg correction; groups sharing a letter are not significantly different (adjusted *P* ≥ 0.05). **(I)** Competitive mating assay in which increasing numbers of WolSEP males competed with WT males for WT females. Egg hatch rates were measured at WolSEP male:WT male:WT female ratios of 0:1:1, 1:1:1, 2:1:1, 5:1:1, and 10:1:1. Points represent biological replicates, and error bars indicate mean ± SD. Egg hatch declined significantly with increasing WolSEP male abundance (overall linear trend, *P* < 0.001), demonstrating reproductive suppression in the presence of competing WT males.

### *Wolbachia* abundance in WolSEP

To assess *Wolbachia* abundance following establishment of WolSEP, we quantified relative *Wolbachia* abundance in WolSEP, the parental LP1 line, and wild-type mosquitoes by quantitative PCR. *Wolbachia* abundance was significantly higher in WolSEP than in LP1 (Tukey’s HSD, adjusted *P* = 0.018), while both WolSEP and LP1 had substantially higher *Wolbachia* abundance than wild-type mosquitoes (adjusted *P* < 0.001; **Fig. 2D**). We additionally used Oxford Nanopore sequencing to independently assess the presence of *Wolbachia* in WolSEP, providing complementary genomic evidence that the infection was retained following establishment of the line **(Fig. S2D).** Together, these results support the successful maintenance of *Wolbachia* in WolSEP.

### WolSEP males retain reproductive function but exhibit reduced longevity

We evaluated male reproductive performance and survival to determine whether establishment of the WolSEP line affected fitness-related traits. Male reproductive performance was assessed by mating WolSEP, LP1, or wild-type males with wild-type females. Reproductive output, measured as the number of eggs produced per ovipositing female, did not differ significantly among groups after accounting for replicate (quasi-Poisson GLM, *F*2,61= 2.22, *P* = 0.118; **Fig. 2E**; **Table S17a-b**). The proportion of females that oviposited following exposure to males differed significantly among groups (binomial GLM, χ² = 6.74, *P* = 0.034). Pairwise comparisons showed a lower proportion of ovipositing females following exposure to LP1 males than to wild-type males (*P* = 0.035), whereas no significant differences were detected between WolSEP and either LP1 (*P* = 0.540) or wild-type males (*P* = 0.121; **Fig. 2F**; **Table S17c-d**). Although oviposition provides an indirect measure of reproductive performance rather than direct confirmation of successful mating, these results suggest that WolSEP males retain reproductive function, with egg production among ovipositing females similar to that of wild-type controls. However, the confidence intervals and approximate minimum detectable effects indicate limited statistical sensitivity to detect smaller differences in both egg production and oviposition success, and biologically meaningful effects on reproductive performance cannot be excluded (**Table S17b and S17d**).

We next compared survival of WolSEP, SEPARATOR-only (AL1016), LP1, and wild-type males under virgin and mated conditions. WolSEP males exhibited significantly reduced survival relative to each of the other three lines under both conditions (all *P* < 0.001; **Fig. 2G, H; Table S18a**). Median survival of WolSEP males was 12 days (95% CI: 10–13) under virgin conditions and 10 days (95% CI: 9–12) under mated conditions, compared with 15–18 days and 14–16 days, respectively, for the other lines. No significant survival differences were detected among the three control lines under virgin conditions (**Fig. 2G; Table S18a**). Under mated conditions, LP1 males exhibited reduced survival relative to AL1016 and wild-type males (**Fig. 2H; Table S18a**), with a median survival of 14 days (95% CI: 13–15) compared with 15–16 days for AL1016 and wild-type males (**Table S18b**). Overall, WolSEP males retained reproductive function, with no significant differences in egg production per ovipositing female or oviposition rate relative to wild-type controls. In contrast, the combined WolSEP line exhibited a significant reduction in male longevity under both virgin and mated conditions.

### WolSEP males suppress egg hatch in competition with wild-type males

We evaluated the competitive performance of WolSEP males by allowing them to compete with wild-type males for wild-type females at increasing WolSEP:WT male ratios. Egg hatch rates differed significantly among treatments (quasibinomial GLM, *F*4,10 = 18.01, *P* < 0.001), with all WolSEP competition treatments producing significantly lower hatch rates than the wild-type control (all Holm-adjusted *P* ≤ 0.008; **Table S19**). Mean egg hatch declined overall from 65.6% in the wild-type control to 36.3%, 41.9%, 26.6%, and 11.9% at WolSEP male ratios of 1:1, 2:1, 5:1, and 10:1, respectively (**Fig. 2I**; **Table S19a**). Moreover, egg hatch exhibited a significant overall decreasing trend with increasing WolSEP male abundance, despite modest variation among intermediate release ratios (quasibinomial GLM, *F*1,13 = 46.54, *P* < 0.001; **Fig. 2I**), indicating an overall release ratio-dependent trend in reproductive suppression. Although no significant pairwise differences were detected among the 1:1:1, 2:1:1, and 5:1:1 WolSEP male:WT male:WT female treatments (all *P* > 0.05), the 10:1:1 treatment produced significantly lower hatch rates than each of the intermediate ratios (all *P* ≤ 0.0159; **Table S19b)**. Relative to the wild-type control, the 10:1:1 treatment reduced the estimated hatch rate by 50.8 percentage points (95% CI: 39.8–61.8; *P* < 0.001). To quantify relative mating competitiveness, we calculated Fried’s competitiveness index (C), which yielded mean values of 0.85 ± 0.21, 0.29 ± 0.06, 0.37 ± 0.26, and 0.59 ± 0.39 (mean ± SD, n = 3) at WolSEP male ratios of 1:1, 2:1, 5:1, and 10:1, respectively (**Table S19**). All mean estimates were below unity, suggesting reduced relative mating competitiveness of WolSEP males under the tested laboratory conditions. Together, these results demonstrate that WolSEP males can substantially reduce egg hatch despite their estimated competitive disadvantage, supporting their potential utility for population suppression.

### High-throughput sorting of WolSEP males by COPAS

To determine whether the WolSEP fluorescent phenotype could support automated male production, first-instar (L1) larvae were analyzed and sorted using a Complex Object Parametric Analyzer and Sorter (COPAS). During initial gate validation, 1,937 larvae were analyzed, of which 951 were classified as GFP+DsRed+ males, 980 as GFP−DsRed+ females, and six remained unclassified (**Fig. 1E**). In an initial sorting test, 1,778 larvae were analyzed, including 900 GFP+DsRed+ males and 875 GFP−DsRed+ females. Of the 900 males identified, 613 were recovered, corresponding to a male recovery rate of 68.1%. No females were detected among the recovered GFP+ larvae by post-sort fluorescence microscopy.

We next evaluated COPAS performance in larger sorting batches. In two independent batches containing 5,214 and 5,905 analyzed larvae, 72.1% and 59.4% of identified GFP+DsRed+ larvae were recovered, respectively. Sorting was completed within 6 min 32 s to 7 min 24 s, corresponding to processing rates of approximately 15–19 events per second. Across all three sorting experiments, all 4,518 recovered GFP⁺ larvae were classified as male, with no females classified by GFP−DsRed+ detected by post-sort fluorescence microscopy, corresponding to 100% observed male purity. To independently validate sex identification, the recovered larvae were reared to the pupal stage, and all resulting pupae examined were morphologically identified as males, with no females detected. Together, these results demonstrate that COPAS can rapidly sort WolSEP males at the first-instar stage with high observed purity, while male recovery efficiency depends on sorting conditions.

To estimate potential sorting capacity at larger production scales, we extrapolated from the recovered-male rates observed in the two larger sorting batches. Batch 1 recovered 2,040 males in 7 min 24 s (4.59 males s⁻¹), whereas Batch 2 recovered 1,865 males in 6 min 32 s (4.76 males s⁻¹). The mean recovery rate of 4.68 males s⁻¹ corresponds to a theoretical capacity of approximately 2.83 million recovered males per week from a single COPAS instrument operating continuously. Assuming 75% instrument utilization to accommodate operational downtime, projected output was approximately 2.12 million males per week per instrument. Because COPAS instruments can operate independently in parallel, projected capacity scales proportionally with instrument number, reaching approximately 8.48 million males per week with four instruments and 16.97 million males per week with eight instruments at 75% utilization (**Table S20b**). These projections represent theoretical sorting capacities and do not account for upstream mosquito production, sample preparation, instrument loading and maintenance, downstream handling, or quality-control requirements.

## Discussion

The application of *Wolbachia*-based incompatible insect technique (IIT) to *Anopheles stephensi* requires reliable production of incompatible males while minimizing the risk of releasing infected females. Here, we developed WolSEP, integrating a dual-color SEPARATOR genetic sex-sorting system with *Wolbachia*-induced cytoplasmic incompatibility (CI) in a single true breeding strain. By integrating genetic sex separation, automated sorting, and *Wolbachia*-induced reproductive incompatibility, WolSEP addresses a major technological barrier to IIT in *Anopheles* mosquitoes.

Previous studies established stable wPip and wAlbB infections in *An. stephensi* that induce strong CI **[13,14]**, while SEPARATOR systems demonstrated genetically encoded sex discrimination across multiple insect species **[21–24]**. WolSEP builds on these advances by combining their complementary functions. The dual-color architecture additionally enables identification of transgenic individuals independently of sex, which is particularly relevant for monitoring inadvertently released females. Accidental release of *Wolbachia*-infected females could enable maternal transmission and establishment of the infection in target populations, potentially undermining suppression **[6]**. The occurrence of low-level residual egg hatch (0.6%) indicates that CI was strong but not absolute, consistent with previous observations in *Wolbachia*-infected *An. stephensi* **[13,14]**. The underlying causes of this residual hatch remain unresolved, and further investigation will be necessary to determine the consistency of CI expression under different rearing and environmental conditions. The reduction in egg hatch when WolSEP males competed with wild-type males demonstrates that they retained sufficient reproductive function to induce substantial incompatibility under laboratory conditions, consistent with the suppression mechanism demonstrated in field applications of *Wolbachia*-based IIT in *Aedes* mosquitoes **[6,8,9]**. Recent field trials have further demonstrated the operational feasibility of IIT, including suppression exceeding 95% in an island population of *Ae. albopictus* using centrally produced and remotely shipped *Wolbachia*-infected mosquitoes **[30]**. Unlike WolSEP, which relies on genetic sex separation to minimize the release of infected females, this approach employed bidirectional cytoplasmic incompatibility as an additional safeguard against population replacement. Further evaluation under semi-field conditions will be necessary to determine the release ratios required for effective suppression.

The molecular architecture of SEPARATOR provides an important advantage over conventional genetic sexing systems. Unlike systems that depend on linkage between a selectable marker and a sex-determining chromosome, SEPARATOR derives sex specificity from alternative splicing of a *doublesex* (*dsx*)-derived cassette. This architecture avoids dependence on marker–sex chromosome linkage and the associated risk of recombination-mediated breakdown, while permitting greater flexibility in transgene integration **[22]**. Although RNA-seq detected low levels of female-associated splice junctions in males, this incomplete transcript-level exclusivity did not compromise phenotypic sex discrimination. This observation highlights that the reliability of splicing-based sex discrimination depends on the resulting phenotype rather than absolute transcript specificity. Importantly, the parental SEPARATOR line AL1016, despite not being maintained as a homozygous line, maintained concordance between fluorescence-based classification and morphological sex across more than 30 generations (**Table S1**), supporting the long-term stability of this splicing-based sex-sorting architecture. In WolSEP, homozygosity of the SEPARATOR insertion is expected to ensure consistent inheritance of the construct, although multigenerational phenotypic stability has not been directly assessed. Furthermore, localization of the SEPARATOR insertion within an intron of *groucho* without a detectable reduction in overall transcript abundance suggests that integration did not substantially disrupt host-gene expression under the conditions examined. Despite these findings, further investigation is warranted to assess potential genetic instability and more subtle effects on host-gene regulation in WolSEP.

A major operational advantage of WolSEP is the ability to separate males and females at the first-instar larval stage, before substantial resources are committed to rearing both sexes. This is particularly important for *Anopheles*, where limited sexual size dimorphism and overlapping pupal size distributions constrain conventional mechanical separation **[17]**. Studies in *An. arabiensis*, for example, found no significant difference in male and female pupal size, limiting the applicability of size-based approaches used in *Aedes* **[10,18]**. Although some *Aedes* pupal sorting systems can process approximately 16 million males per week **[31]**, these technologies are not directly transferable to *Anopheles*. Fluorescence-based sorting overcomes this constraint by identifying sex independently of morphological differences and sex-chromosome linkage **[19,25]**. Early female exclusion could also reduce rearing-space requirements, food consumption, water use, and downstream handling, although these potential efficiencies remain to be quantified under mass-production conditions.

Automated fluorescence-based sorting also offers a potential route toward production at operationally relevant scales. Previous SEPARATOR-based sorting in *Ae. aegypti* processed more than 100,000 first-instar larvae at rates approaching 740 larvae per minute, with female contamination reduced to 0.01–0.03% following quality-control re-sorting **[25]**. Related genetic approaches have achieved similarly high throughput and low female contamination **[32]**. Although WolSEP currently operates at lower throughput, its observed recovery rate of approximately 281 males per minute corresponds to a theoretical capacity of 2.1 million males per week per instrument at 75% utilization, potentially reaching 8.5 million males per week with four instruments operating in parallel (**Table S20a,b**). These projections represent sorting capacity rather than demonstrated production output and do not account for upstream rearing, sample preparation, maintenance, or downstream quality control. Importantly, all 4,518 recovered larvae exhibited the expected male-specific fluorescence phenotype, with no fluorescence-classification errors detected during post-sort examination. Furthermore, all resulting pupae examined were morphologically identified as males, providing independent confirmation of sex among individuals reaching the pupal stage. Previous modelling of *Wolbachia*-based IIT in *Ae. aegypti* suggests that female contamination probabilities of 10⁻⁶ or lower may be necessary to minimize the risk of unintended *Wolbachia* establishment under certain release scenarios **[33]**. Although these thresholds depend on release strategy and population dynamics, they highlight the need for larger-scale validation incorporating independent morphological confirmation before field deployment. Additional safeguards, including independent quality control, post-release surveillance, and contingency plans in the event of sex-sorting failure, should be considered before field implementation. The constitutive DsRed marker may facilitate monitoring of inadvertently released transgenic females. Given that IIT programs have already demonstrated releases of millions of incompatible *Aedes* males, including 14.4 million during a California field trial **[8]**, and successful suppression through centralized production and shipment of *Wolbachia*-infected eggs **[30]**, these findings suggest that automated fluorescence-based sorting could provide a practical route toward scalable male-only production in *An. stephensi*.

Beyond *Wolbachia*-based IIT, the modular design of SEPARATOR could support other genetic biocontrol strategies requiring reliable sex separation. Because sex discrimination is genetically separable from the mechanism responsible for sterility or population suppression, SEPARATOR could potentially be integrated with irradiation-based sterile insect technique (SIT), precision-guided sterile insect technique (pgSIT), or gene-drive production systems **[34]**. In SIT, early sex separation could facilitate male-only production before irradiation, while in pgSIT it could streamline the parental cross for the generation and selection of sterile males **[10,35]**. For gene-drive systems, SEPARATOR could facilitate controlled breeding, colony maintenance, and quality control without necessarily being genetically linked to the drive construct. Although these applications remain to be experimentally validated, the ability to optimize sex sorting independently of the suppression mechanism could extend the utility of SEPARATOR beyond the specific *Wolbachia* infection and mosquito species examined here.

Several limitations remain. All experiments were conducted under laboratory conditions, which may not predict field performance due to differences in mating behavior, dispersal, environmental stress, and population density. Although no significant differences in egg production or the proportion of ovipositing females were detected between WolSEP and wild-type males, the estimated reduction in oviposition rate (−16.3 percentage points; 95% CI: −37.0 to 4.5) does not exclude a biologically meaningful reduction in reproductive performance. Moreover, because oviposition is an indirect measure of mating success, direct assessment is needed to clarify whether WolSEP males exhibit reduced mating performance. Fried’s competitiveness indices were generally below unity, suggesting reduced mating competitiveness of WolSEP males relative to wild-type males. This disadvantage may necessitate higher release ratios and consequently greater production capacity. Although egg hatch generally decreased with increasing WolSEP male abundance, the nonmonotonic response at intermediate ratios and variability in competitiveness estimates among replicates highlight the need for further evaluation under semi-field conditions to establish effective release strategies.

WolSEP males also exhibited reduced longevity relative to SEPARATOR-only, *Wolbachia*-only, and wild-type controls under virgin and mated conditions. Previous studies have reported contrasting effects of *Wolbachia* infection on *An. stephensi* longevity, with wAlbB associated with increased lifespan under certain conditions and wPip associated with reduced lifespan **[14,36]**. The reduced longevity observed in LP1 males under mated conditions suggests that wPip infection may contribute to the survival phenotype. However, the shorter lifespan of WolSEP males relative to both parental lines suggests that additional factors, including genetic background or interactions between infection and transgene expression, may contribute to this phenotype. Reduced longevity could further limit mating opportunities following release, although its operational impact will depend on male dispersal, mate encounter rates, and the timing and duration of mating activity under field conditions **[37]**. Further assessment across genetic backgrounds and environmental conditions is therefore warranted.

In addition to these biological limitations, male recovery efficiency varied among sorting batches, highlighting the need to optimize instrument settings, sample preparation, and quality-control procedures. From a regulatory perspective, WolSEP differs from conventional *Wolbachia*-based IIT in that all released males would be genetically modified. Its field deployment may therefore be subject to additional regulatory and biosafety requirements, depending on the jurisdiction.

Future work should prioritize semi-field evaluation of mating competitiveness, large-scale validation of female exclusion, and integration of automated sorting with mass-rearing and quality-control systems. Resolving the reduced longevity phenotype and optimizing male recovery will also be important for operational deployment. By combining early-stage genetic sex discrimination with *Wolbachia*-induced reproductive incompatibility, WolSEP establishes a foundation for scalable male-only IIT in *An. stephensi* and illustrates the broader potential of modular sex-sorting technologies for insect population control.

## Materials and Methods

### Mosquito lines and rearing

The *Wolbachia*-infected LP1 line harbors the wPip strain, originally isolated from *Culex pipiens molestus*. The LP1 line was provided by the Xi laboratory. The wPip strain was previously transinfected into the *Anopheles stephensi* Hor genetic background as described previously [14] and the resulting mosquito line was subsequently outcrossed to the *An. stephensi* Liston (LIS) strain by the Xi laboratory. The wild-type UCISS2018 strain was used as the wild-type comparator in this study. The dual-color SEPARATOR line AL1016 and the combined *Wolbachia*–SEPARATOR line WolSEP (AL1020) were generated as described below.

Mosquitoes were maintained at 28 °C and 50–80% relative humidity under a 12 h:12 h light–dark photoperiod. Adults were housed in 24.5 × 24.5 × 24.5 cm cages (BugDorm) and provided continuous access to 10% sucrose solution. Females were blood-fed on anesthetized mice for approximately 10 min, and oviposition cups were provided three days after blood feeding. Eggs were maintained for an additional four days before hatching in water trays. Larvae were reared in Cambro food pans (Nationwide Fab LLC) containing approximately 2 L of deionized water and fed ground cat food (Nestlé Purina PetCare). For crosses requiring virgin adults, pupae were separated by sex before emergence based on sexually dimorphic genital lobe morphology at the terminal abdominal segments beneath the paddles. Unless otherwise specified, these husbandry and crossing conditions were used throughout the study.

### Generation of a dual-color SEPARATOR line

The dual-color SEPARATOR construct 1184S4 was generated using a *piggyBac* transformation vector containing a *doublesex* (*dsx*)-derived sex-specific splicing cassette within the EGFP coding sequence and a constitutively expressed Opie2-driven DsRed marker (**Fig. 1B,C**). Transgenic *An. stephensi* were generated by embryo microinjection using a *piggyBac*-mediated transformation system. Pre-blastoderm embryos were co-injected with the 1184S4 construct and a helper plasmid expressing *piggyBac* transposase [35]. Surviving G0 adults were crossed with wild-type mosquitoes, and transgenic progeny were identified by EGFP and DsRed fluorescence. Two independent transgenic lines, AL1016 and AL1016b, were established and outcrossed to wild-type mosquitoes for four generations. At each generation, transgenic individuals were identified and retained by fluorescence screening using a stereomicroscope equipped with EGFP and DsRed filter sets. Screening was performed at the L2–L3 larval stages to minimize handling-associated mortality. Fluorescence-based sex assignments were subsequently validated at the pupal stage using sexually dimorphic genital morphology.

The genomic insertion site of the SEPARATOR construct was identified by inverse PCR using a protocol adapted from the previously described SEPARATOR system in *An. stephensi* [22]. Primers targeting the *piggyBac* flanking regions were modified to amplify genomic DNA adjacent to the transgene insertion (**Table S21**). Amplified products were Sanger sequenced, and flanking sequences were mapped to the *An. stephensi* reference genome using BLAST [38]. The SEPARATOR insertion mapped to an intron of *groucho* (LOC118504642) on chromosome 2 at NC_050202.1:71373239–71373244. The insertion site was further evaluated by locus-specific PCR and independently confirmed by Nanopore sequencing as described below (**Fig. S1**).

### Generation of the WolSEP line

To establish a line carrying both *Wolbachia* and the SEPARATOR transgene, females from the LP1 line were crossed with males from the dual-color SEPARATOR line AL1016. The resulting progeny were backcrossed to AL1016 through F3 while selecting for both *Wolbachia* infection and the SEPARATOR transgene. At each generation, individual females were isolated for oviposition to establish iso-female broods, with the number of females screened determined by progeny availability (**Table S2**). Broods were screened for the SEPARATOR transgene by fluorescence and for *Wolbachia* infection by PCR. Genomic DNA was extracted from individual females using a single-insect squish-buffer protocol containing 10 mM Tris-HCl, 1 mM EDTA, 25 mM NaCl, and Proteinase K. Samples were incubated at 37 °C, followed by heat inactivation at 95 °C. *Wolbachia* infection was detected using *BamA*-specific primers, with *An. stephensi rps6* primers used as a DNA-quality control, as described previously [14] (**Table S21**). Broods lacking the SEPARATOR phenotype or derived from *Wolbachia*-negative females were excluded, and selected progeny were pooled for propagation to the next generation.

Following establishment of *Wolbachia* infection, selection was directed toward establishing a SEPARATOR-homozygous line while maintaining *Wolbachia*. Individual females were isolated for oviposition, and broods in which 100% of progeny exhibited the SEPARATOR fluorescence phenotype were retained. Homozygosity was inferred from the consistent recovery of 100% fluorescent progeny across successive generations. The resulting stable *Wolbachia*-infected, homozygous SEPARATOR line was designated WolSEP and used for all subsequent experiments.

### Nanopore sequencing and genomic characterization

Nanopore sequencing was performed to characterize the genomic integration, structural integrity, and copy number of the SEPARATOR transgene and to assess *Wolbachia* genomic representation in WolSEP. High-molecular-weight genomic DNA was extracted from a pool of eight freshly collected adult males and eight adult females using the DNeasy Blood & Tissue Kit (QIAGEN) according to the manufacturer’s instructions. A sequencing library was prepared using a ligation sequencing gDNA - Native Barcoding Kit 24 (V14 - SQK-NBD114.24, Oxford Nanopore). The WolSEP library was multiplexed with an independent sample and sequenced on a single MinION flow cell for 72 h. Reads were demultiplexed before downstream analysis.

Nanopore reads were assembled *de novo* using Flye. To identify the SEPARATOR insertion site, the 1184S4 vector sequence was aligned to the *de novo* assembly, and genomic sequences flanking the transgene insertion were mapped to the *An. Stephensi* UCI_ANSTEP_V1.0 reference genome (GCF_013141755.1). Raw Nanopore reads were additionally aligned to the identified insertion locus to validate the transgene–genome junctions and assess the presence of wild-type reads spanning the insertion site. Transgene structural integrity was evaluated by aligning both raw Nanopore reads and the transgene-containing assemblies to the 1184S4 vector sequence. Relative transgene genomic representation was assessed by dividing the mean sequencing depth of the 1184S4 sequence by the mean sequencing depth of the two autosomes. To characterize *Wolbachia* genomic representation, Nanopore reads were jointly aligned to the *An. stephensi*UCI_ANSTEP_V1.0 reference genome and the wPip reference genome (GCF_000073005.1). Mean sequencing depth and genome-wide coverage were calculated for the *An. stephensi* chromosomes and the wPip reference genome. Relative *Wolbachia* genomic representation was estimated by dividing the mean sequencing depth of the wPip reference genome by the mean autosomal sequencing depth.

### RNA sequencing and transcriptomic analysis

RNA sequencing (RNA-seq) was performed to characterize sex-specific splicing of the SEPARATOR transgene, assess expression of *groucho* at the genomic insertion locus, and compare transcriptomic profiles between WolSEP and LP1 mosquitoes. Total RNA was extracted from pools of five adult mosquitoes per sample, with three biological replicates for each sex and genotype, yielding 12 libraries in total. RNA extraction and genomic DNA removal were performed using the miRNeasy Tissue/Cells Advanced Mini Kit (QIAGEN, Cat. No. 217604). Library preparation and sequencing were performed as previously described [25]. Libraries were sequenced using 50-bp paired-end reads (PE50) to an average depth of approximately 20 million reads per sample. Sequencing reads were aligned to the *An. stephensi* UCI_ANSTEP_V1.0 reference genome (NCBI accession GCF_013141755.1) using STAR. Gene-level read counts were quantified using featureCounts with the GCF_013141755.1_UCI_ANSTEP_V1.0_genomic.gtf annotation. Counts were converted to transcripts per million (TPM) and fragments per kilobase of transcript per million mapped reads (FPKM) using a custom Perl script, and NCBI gene annotations were incorporated into the resulting datasets. Library clustering and principal component analysis (PCA) were performed in R using TPM values to assess sample relationships and identify potential outliers. Sex-specific splicing of the SEPARATOR transgene was assessed by examining splice-junction reads mapped to the engineered *dsx* splicing cassette. Junction-read counts and read coverage across the transgene were used to quantify the relative abundance of male- and female-associated splice junctions in each sex. Expression of *groucho* (LOC118504642), the gene containing the SEPARATOR insertion, was compared between WolSEP and LP1 separately in males and females using DESeq2. Genome-wide differential expression between WolSEP and LP1 was analyzed separately for males and females using DESeq2. Differential expression between males and females was also analyzed separately within WolSEP and LP1. Genes with a Benjamini–Hochberg-adjusted *P* value < 0.05 were considered differentially expressed. To independently assess sex-specific splicing of endogenous *dsx*, splice junctions for sequencing reads that were uniquely aligned to the native *An. stephensi dsx* locus (LOC118506880) were quantified in male and female samples. The reads do not possess secondary alignments to the SEPARATOR transgene allowing us to unambiguously assess endogenous male- and female-specific *dsx* isoforms independently of transgene-derived transcripts. GO annotations for the GCF_013141755.1 genome were downloaded from NCBI and term enrichment analyses for biological process, molecular function, and cellular component ontologies were performed with R package topGO using weight01 algorithm and fisher statistic [39].

### Quantification of *Wolbachia* relative abundance by qPCR

Relative *Wolbachia* abundance was quantified by qPCR using individual whole-body 7-day-old adult males from WolSEP, LP1, and wild-type lines. The *Wolbachia BamA* gene was used as the target and the *An. stephensi rps6* gene as the host reference for normalization. Primer sequences were obtained from a previous study [14] (**Table S21**). Relative *Wolbachia* abundance was calculated using the 2^−ΔCt method, where ΔCt = Ct(*BamA*) − Ct(*rps6*). Six individual mosquitoes per line were analyzed as biological replicates, with each DNA sample assayed in two technical replicates. Mean Ct values from the technical replicates were used to calculate the relative abundance for each biological replicate. For statistical analysis, 2^−ΔCt values were log10-transformed.

### Cytoplasmic incompatibility assay

Cytoplasmic incompatibility (CI) was assessed by crossing 30 WolSEP males with 30 wild-type females. Compatible control crosses were performed in parallel: wild-type males × wild-type females, wild-type males × WolSEP females, and WolSEP males × WolSEP females. All crosses were established at a 1:1 male-to-female ratio (30 males:30 females). Three independent biological replicates were established for each crossing combination.

Following mating, females were blood-fed and provided with oviposition substrates. The total number of eggs laid and the number of larvae that hatched within 1–2 days after oviposition were recorded for each cross. Egg hatch rate was calculated as the number of hatched larvae divided by the total number of eggs laid × 100. Egg coloration was also documented as an indicator of embryonic development.

### Male reproductive performance assay

Male reproductive performance was assessed using individual female oviposition assays. For each experimental group, 30 WolSEP, LP1, or wild-type males were crossed with 30 wild-type females. Following mating and blood feeding, females were individually transferred to *Drosophila* vials containing water and a piece of paper towel as an oviposition substrate. Three independent replicate experiments were performed. Five days after females were isolated for oviposition, egg and larval counts were recorded for each vial. Reproductive output was quantified as the number of eggs laid per ovipositing female. Mating success was estimated as the proportion of individually isolated females that oviposited. Females that did not lay eggs were therefore included in the mating-success analysis but excluded from the analysis of reproductive output.

### Male survival assay

Male survival was assessed in newly emerged WolSEP, SEPARATOR-only (AL1016), LP1, and wild-type males under virgin and mated conditions. For each line and mating condition, three biological replicates were established, with 30 males per replicate. For the mated condition, 30 wild-type virgin females were introduced into each cage at a 1:1 male-to-female ratio. Virgin males were maintained without females. Mortality was recorded daily, and dead males were removed from the cages until all males had died.

### Male competition assay

Male mating competitiveness was assessed by competing WolSEP males with wild-type males for wild-type females. Experimental cages were established at WolSEP male:wild-type male:wild-type female ratios of 0:1:1, 1:1:1, 2:1:1, 5:1:1, and 10:1:1, corresponding to 0:30:30, 30:30:30, 60:30:30, 150:30:30, and 300:30:30 mosquitoes, respectively. Each treatment was evaluated using three independent biological replicates.

Following mating and blood feeding, females were allowed to oviposit. The total number of eggs laid and the number of larvae that hatched within 1–2 days after oviposition were recorded for each cage. Egg hatch rate was calculated as the number of hatched larvae divided by the total number of eggs laid × 100.

### COPAS sorting

First-instar (L1) larvae were collected on filter paper and concentrated to increase larval density before sorting. Concentrated larvae were transferred to 50-mL conical tubes and subjected to automated fluorescence-based sorting using a COPAS Infinity-1000 large-particle flow cytometer (Union Biometrica). Instrument operation, data acquisition, and gating were performed using FlowPilot software (Union Biometrica). Events were initially gated using time of flight (TOF) and extinction to distinguish mosquito material from debris. Embryos were subsequently excluded based on Red-612 fluorescence and extinction peak height. The remaining larval events were classified according to Green-512 and Red-612 fluorescence: GFP⁺DsRed⁺ larvae were classified as males, whereas DsRed⁺-only larvae were classified as females (**Fig. 1E**). GFP⁺DsRed⁺ events were gated for automated collection. Instrument settings and gating parameters were adapted from previously established COPAS sorting conditions for *An. gambiae* and *Ae. aegypti* [19,25]. Sorted larvae were collected into 50-mL conical tubes and immediately examined by fluorescence microscopy to verify the expected male-specific fluorescence. Sex was subsequently confirmed in the resulting pupae examined using sexually dimorphic genital morphology.

## Statistical analysis

All statistical analyses were performed and figures were generated using R version 4.3.1 (R Core Team, 2023).

Relative *Wolbachia* abundance was analyzed by one-way analysis of variance (ANOVA) using log10-transformed 2^−ΔCt values, followed by Tukey’s honestly significant difference (HSD) test for pairwise comparisons.

Hatch rates in the cytoplasmic incompatibility (CI) assay were analyzed using a quasibinomial generalized linear model (GLM), with cross type and experimental replicate included as fixed effects to account for overdispersion (Pearson dispersion, φ = 7.475). The overall effect of cross type was assessed using an F-test, followed by pairwise comparisons with Holm-adjusted P values. Pairwise effect sizes are reported as mean differences in hatch rates (percentage points) with corresponding unadjusted 95% confidence intervals.

Male reproductive output was assessed through mating success (the proportion of females that oviposited) and egg production among ovipositing females, using binomial and quasi-Poisson GLMs, respectively, with male line and experimental replicate included as fixed effects. Overall group differences were assessed using chi-square and F-tests, respectively. Pairwise comparisons were performed with Holm-adjusted *P*-values and corresponding Bonferroni-adjusted 95% confidence intervals for effect sizes. Approximate minimum detectable effects (MDEs) were calculated using model-derived standard errors, assuming 80% power and a Bonferroni-adjusted significance threshold.

Adult survival under virgin and mated conditions was analyzed separately using Kaplan–Meier survival curves. Overall differences in survival among mosquito lines were assessed using log-rank tests. Pairwise comparisons between mosquito lines were performed using log-rank tests, with *P*-values adjusted for multiple comparisons using the Benjamini–Hochberg method.

Male mating competition was analyzed using a quasibinomial generalized linear model (GLM), with competition treatment included as a categorical predictor to account for overdispersion (Pearson dispersion, φ = 32.2). Overall differences among competition treatments were assessed using an F-test. All 10 pairwise comparisons among the five competition treatments were performed using estimated marginal means on the response scale, with effect sizes reported as percentage-point differences and 95% confidence intervals. Pairwise *P*-values were adjusted for multiple comparisons using the Holm method. To test for an overall trend associated with increasing WolSEP male abundance, a separate quasibinomial GLM was fitted with the WolSEP male ratio specified as a numeric predictor (0, 1, 2, 5, or 10). Fried’s competitiveness index (*C*) was calculated for each biological replicate using the corresponding wild-type control hatch rate and the observed residual hatch rate of 0.62% (11/1,778 eggs). Competitiveness indices are presented as mean ± SD across three independent biological replicates per treatment.

For COPAS sorting, the one-sided 95% upper confidence bound on the female-contamination probability was estimated using the exact binomial method, assuming independent observations. For zero females among 4,518 observations, the upper bound was calculated as 1 − 0.05^(1/4518) = 0.000663 (0.0663%).

## Data availability statement

Complete plasmid maps and sequences have been deposited with Addgene (plasmid #256322). The dual-color SEPARATOR line AL1016 and the WolSEP line generated in this study are available from the Akbari Laboratory upon reasonable request. The LP1 line is available from the Xi Laboratory upon reasonable request. All Illumina and nanopore sequencing data are available at NCBI SRA, BioProject PRJNA1540382.

## Ethical Conduct of Research

All animal procedures were conducted in accordance with National Institutes of Health guidelines and were approved by the University of California San Diego Institutional Animal Care and Use Committee (IACUC; Protocol #S17187) and Biological Use Authorization program (BUA #R2401). This study did not involve human participants or human-derived samples.

## Acknowledgements

This work was supported by an NIH award (R01AI190001, R21AI196522) awarded to O.S.A. The funders had no role in study design, data collection, analysis, the decision to publish, nor the preparation of the manuscript. We thank Judy Ishikawa for helping to rear all mosquito strains produced in this study. We thank Louis Chan and Madison Hejny for assistance with mosquito husbandry, Han Wei for providing the LP1 maintenance protocol, and Michelle Bui and Rebeca Carballar for advice and technical guidance on COPAS sorting.

## Author Contributions

O.S.A. conceptualized and supervised the study. F.C. and C.C. performed the experiments and collected the data. I.A. performed Nanopore and RNA sequencing and associated bioinformatic analyses. J.L. generated the plasmid used in this study. O.S.A. and F.C. wrote the original draft of the manuscript. Z.X. contributed to manuscript review and editing. All authors reviewed and approved the final manuscript.

## Supplementary Figures

**Figure S1.**
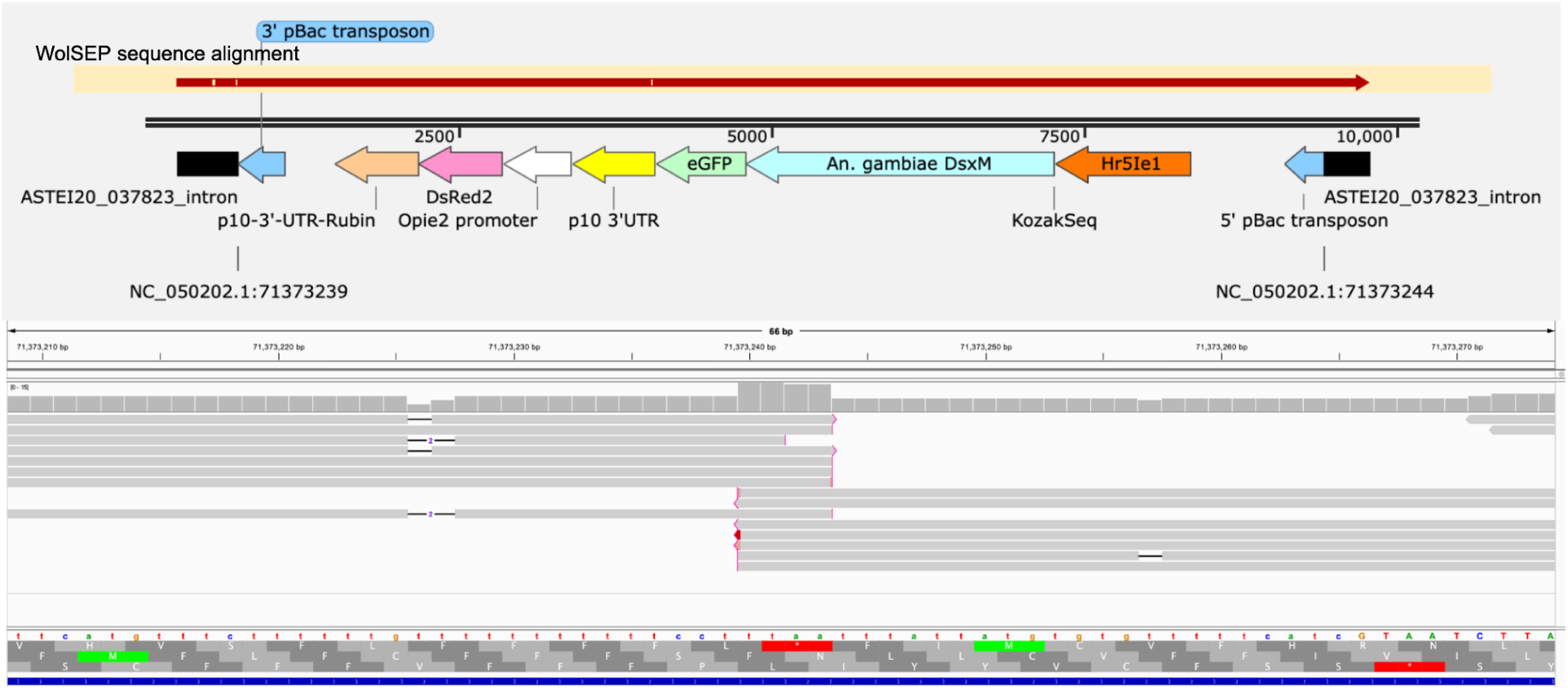
Genomic insertion site and Nanopore validation of the dual-color SEPARATOR construct in WolSEP. Schematic illustrating the organization and orientation of the piggyBac-integrated SEPARATOR transgene within an intron of *groucho* (ASTEI20_037823; LOC118504642) on chromosome 2 of *Anopheles stephensi*. The construct contains the constitutively expressed DsRed marker and the *dsx*-derived sex-specific EGFP expression cassette, flanked by the 5′ and 3′ piggyBac transposon boundaries. The insertion was mapped to the genomic region NC_050202.1:71373239–71373244. Integrative Genomics Viewer (IGV) tracks show Nanopore sequencing reads aligned to the insertion locus, supporting the expected transgene–genome junctions and confirming integration at the identified genomic location. The absence of reads spanning the corresponding wild-type insertion site is consistent with a homozygous insertion.

**Figure S2.**
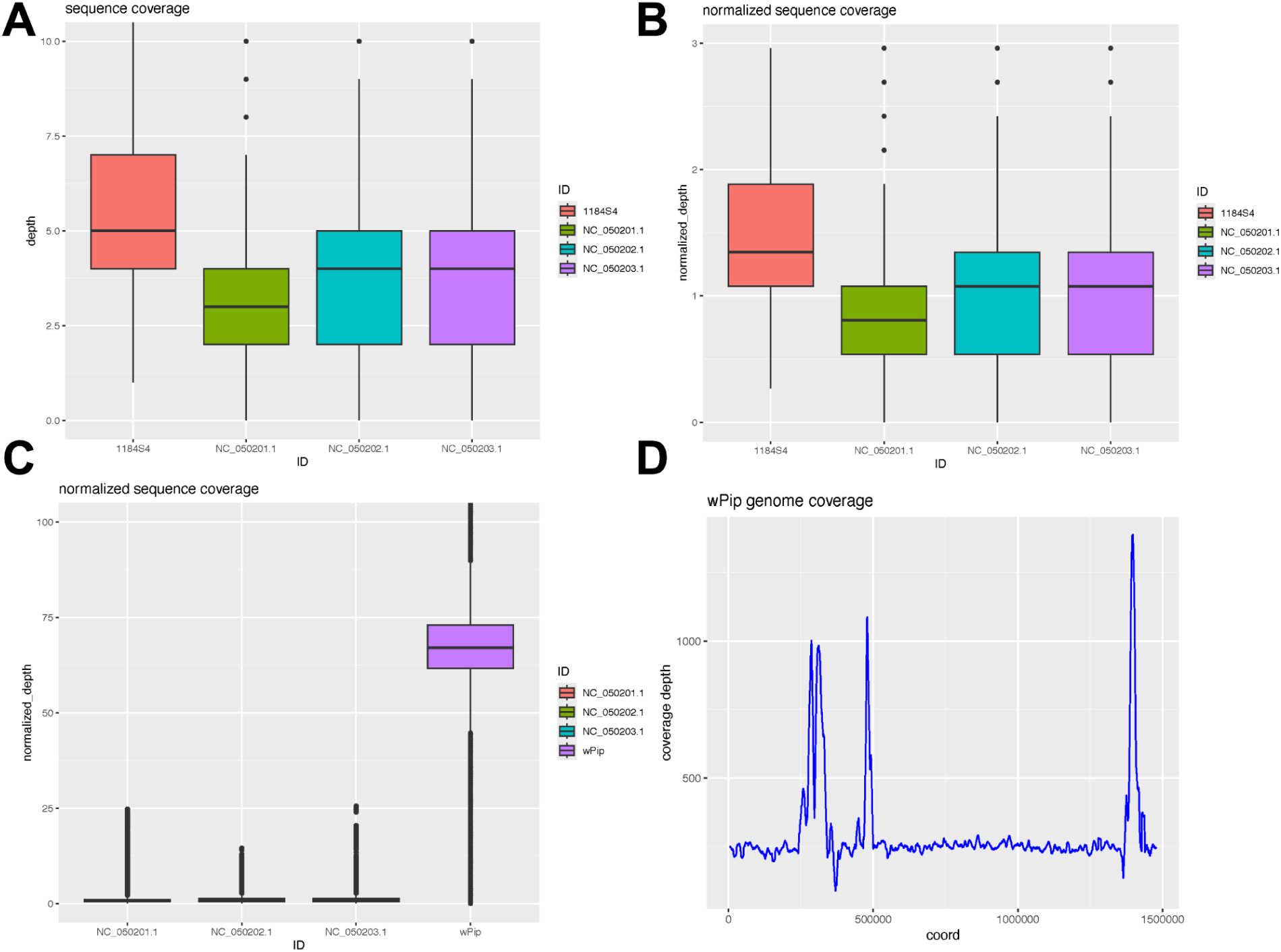
Nanopore sequencing-depth distributions of the SEPARATOR construct, host chromosomes, and wPip genome in WolSEP. **(A)** Nanopore sequencing-depth distributions across the SEPARATOR construct (1184S4) and the three *Anopheles stephensi* chromosomes (NC_050201.1, NC_050202.1, and NC_050203.1). **(B)** Sequencing-depth distributions normalized to mean host genomic coverage, showing comparable representation of the SEPARATOR construct and host chromosomes, consistent with a single-copy transgene insertion. **(C)** Normalized sequencing-depth distributions for the three *An. stephensi* chromosomes and the *Wolbachia* wPip genome, demonstrating substantially greater relative genomic representation of wPip compared with the host genome. **(D)** Nanopore sequencing depth across the wPip reference genome, showing broad genome-wide coverage with several localized regions of elevated sequencing depth, potentially corresponding to repetitive genomic regions. Together, these analyses support single-copy SEPARATOR integration and confirm abundant wPip genomic DNA in the established WolSEP line. In panels A–C, boxes represent the interquartile range, horizontal lines indicate medians, and whiskers extend to the most extreme values within 1.5 times the interquartile range.

**Figure S3.**
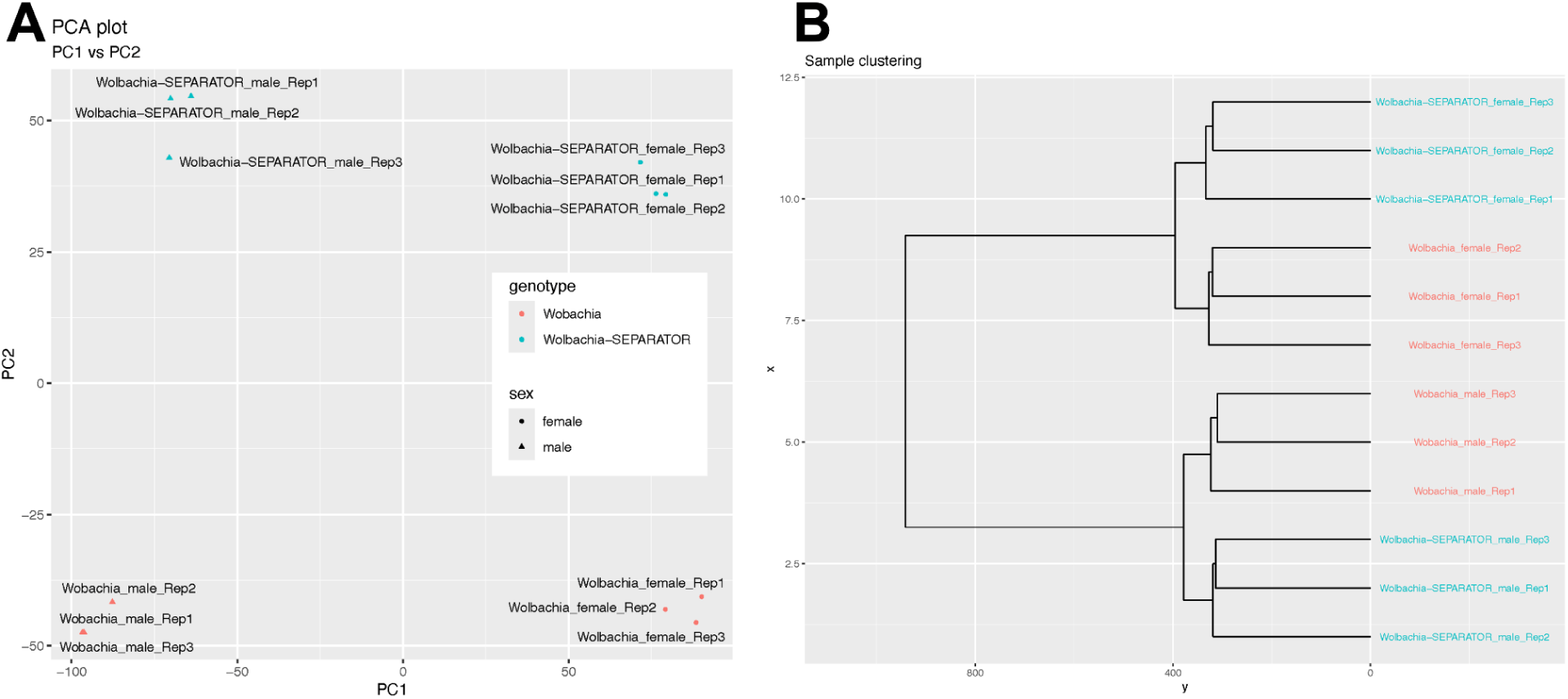
Principal component and hierarchical clustering analyses of RNA-seq samples from WolSEP and LP1 mosquitoes. **(A)** Principal component analysis (PCA) of RNA-seq gene-expression profiles from male and female WolSEP and LP1 mosquitoes, with three biological replicates per sex and genotype (12 samples total). Samples separate according to sex and genotype, with biological replicates clustering together and no apparent outliers. **(B)** Hierarchical clustering of the same RNA-seq samples based on gene-expression profiles. Biological replicates cluster according to sex and genotype, consistent with the sample relationships observed by PCA. Together, these analyses demonstrate reproducible transcriptional profiles among biological replicates and distinguishable expression patterns between sexes and mosquito lines.

**Figure S4.**
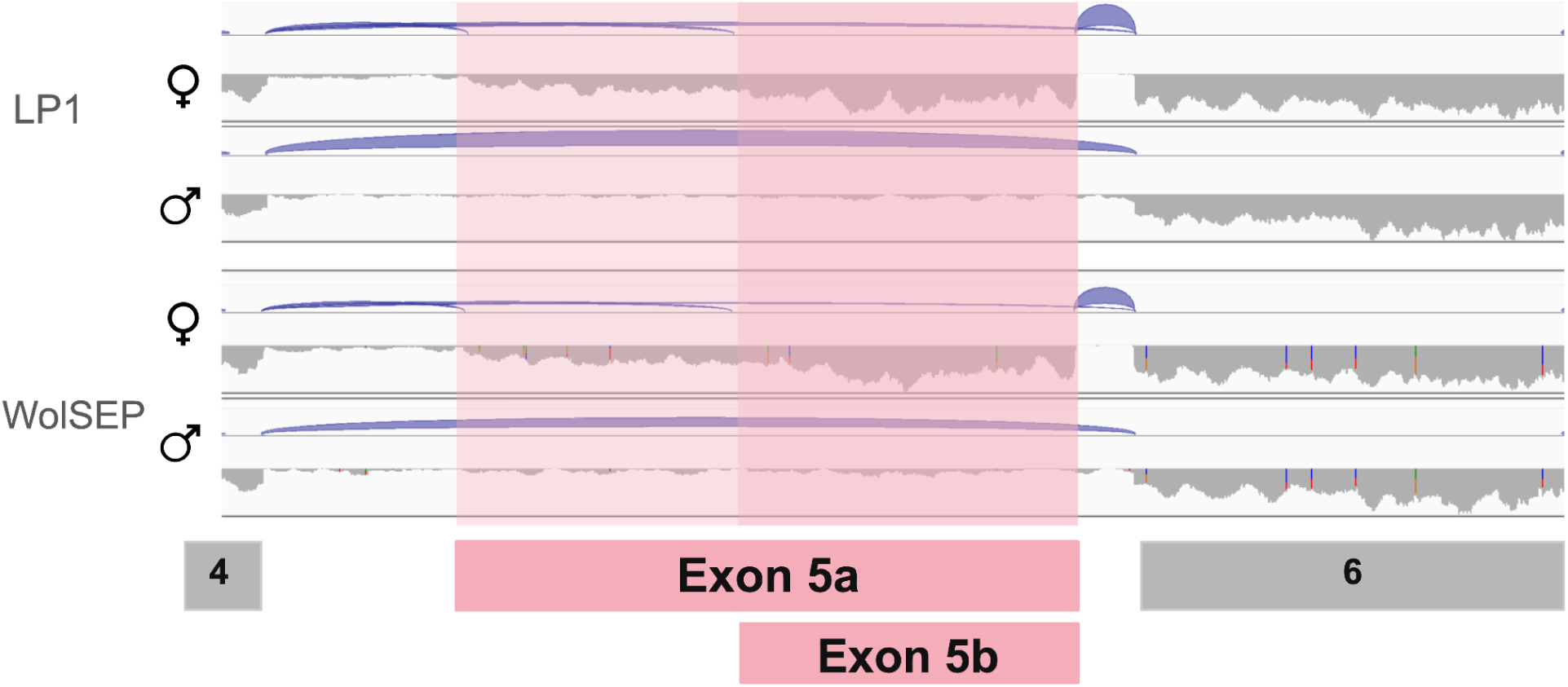
Sex-specific alternative splicing of endogenous *doublesex* (*dsx*) in LP1 and WolSEP mosquitoes. RNA-seq read coverage and splice-junction analysis across endogenous *dsx* exons 4–6 in male and female LP1 and WolSEP mosquitoes. Pink shading highlights the female-associated exon 5 regions, including exon variants 5a and 5b, as indicated in the gene schematic. Female samples predominantly exhibit exon 5 inclusion, whereas male samples predominantly exhibit exon 5 skipping through direct splicing between exons 4 and 6. Similar sex-specific splice-junction patterns are observed in LP1 and WolSEP, indicating that integration of the SEPARATOR transgene was not associated with an apparent alteration in endogenous *dsx* alternative splicing.

**Figure S5.**
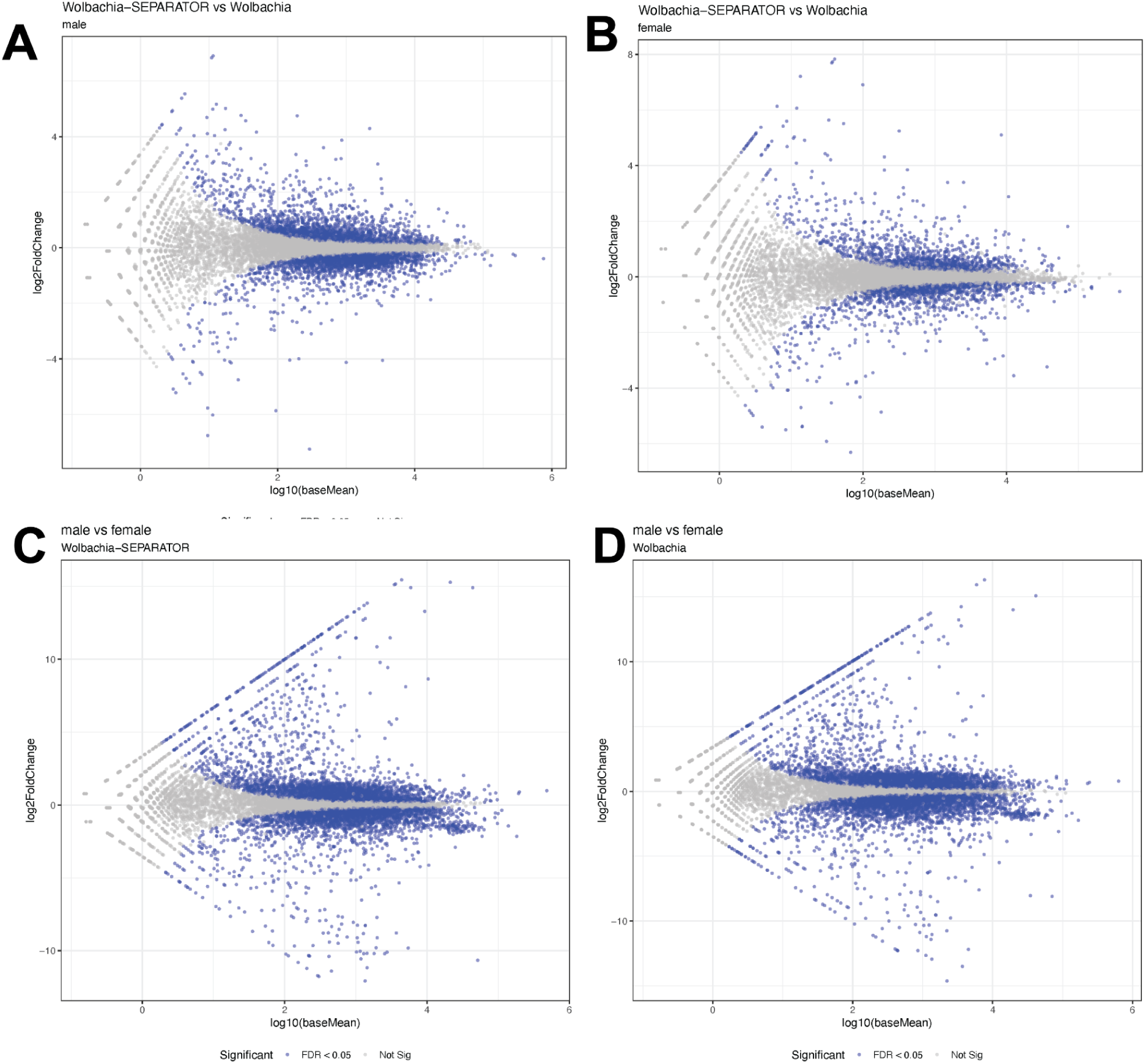
Differential gene expression between WolSEP and LP1 mosquitoes and between sexes. MA plots showing genome-wide differential gene expression in *Anopheles stephensi*. **(A–B)** Differential expression between WolSEP and LP1 in **(A)** males and **(B)** females, with log₂ fold change representing WolSEP relative to LP1. (C–D) Sex-biased differential expression between males and females within **(C)** WolSEP and **(D)** LP1, with log₂ fold change representing male relative to female expression. The x-axis represents log₁₀-transformed mean normalized expression (baseMean), and the y-axis represents log₂ fold change. Genes with a Benjamini–Hochberg-adjusted *P* < 0.05 are shown in blue, whereas nonsignificant genes are shown in gray. Differential expression patterns reveal substantial transcriptional differences between WolSEP and LP1 and widespread sex-biased gene expression within both lines.

## Supplementary Tables

**Supplementary Table S1.** Fluorescence-based sex classification and validation of the dual-color SEPARATOR line AL1016. Numbers of GFP⁺DsRed⁺ and DsRed⁺-only larvae classified during initial characterization (G2–G4) and long-term colony maintenance (G26, G30, and G31). Fluorescence-based sex assignments were validated by morphological sexing at the pupal stage. GFP⁺DsRed⁺ individuals were classified as males and DsRed⁺-only individuals as females. No females were detected among GFP⁺DsRed⁺ individuals, and no males were detected among DsRed⁺-only individuals across the generations examined.

| **Sorting period** | **Generation** | **Total larvae (n)** | **GFP<sup>+</sup>DsRed<sup>+</sup>** |  |  | **DsRed<sup>+</sup> only** |  |  |
|  |  |  | **larvae** | **Male pupae** | **Female pupae** | **larvae** | **Male pupae** | **Female puape** |
|---|---|---|---|---|---|---|---|---|
| **Initial sorting** | G2 | 88 | 47 | 41 | 0 | 41 | 0 | 36 |
|  | G3 | 221 | 116 | 110 | 0 | 105 | 0 | 97 |
|  | G4 | 289 | 172 | 165 | 0 | 117 | 0 | 103 |
| **Maintenance sorting** | G26 | 1,035 | 532 | 480 | 0 | 503 | 0 | 463 |
|  | G30 | 1,247 | 613 | 597 | 0 | 634 | 0 | 610 |
|  | G31 | 910 | 478 | 436 | 0 | 432 | 0 | 410 |
| **Total** |  | **3,790** | **1,958** | **1,829** | **0** | **1,832** | **0** | **1,719** |

**Supplementary Table S2.** Establishment and selection for homozygosity of the *Wolbachia*–SEPARATOR line WolSEP. Summary of crosses and family-level screening during establishment of WolSEP. LP1 females were initially crossed with dual-color SEPARATOR (AL1016) males, followed by backcrossing and selection for both *Wolbachia* infection and the SEPARATOR fluorescence phenotype. Beginning at F6, selection focused on establishing a line homozygous for the SEPARATOR insertion while retaining *Wolbachia*. Fully fluorescent broods were defined as broods in which all recovered progeny displayed the SEPARATOR fluorescence phenotype. Three F8 founder families produced exclusively fluorescent F9 progeny, and one continued to produce exclusively fluorescent progeny at F10.

| **Generation** | **Phase** | **Set-ups (n)** | **Egg-laying females (n)** | **Hatched broods (n) \*** | **Brood mortality (n)** | **Fully fluorescent broods (n)** | ***Wolbachia*-positive (n)** | **Viable offspring** | **Notes** |
|---|---|---|---|---|---|---|---|---|---|
| F1 | Establishment | 30 | 15 | 11 | 0 | — | 8 | Yes | — |
| F2 | Establishment | 30 | 21 | 15 | 1 (1st instar) | — | 5 | Yes | — |
| F3 | Establishment | 30 | 14 | 12 | 0 | — | 10 | Yes | — |
| F4 | Establishment | 43 | 24 | 16 | 0 | — | 15 | Yes | 1 DNA failed |
| F5 | Establishment | 49 | 33 | 26 | 0 | — | 26 | Yes | — |
| F6 | Homozygosing | 22 | 15 | 12 | 0 | 6 | — | No | — |
| F7 | Homozygosing | 40 | 31 | 0 | 0 | — | — | No | — |
| F8 | Homozygosing | 27 | 18 | 15 | 0 | 10 | — | — | — |
| F9* | Homozygosing | 136 | 37 | 23 | 0 | 7 | — | Yes | — |
| F10** | Homozygosing | 60 | 24 | 20 | 0 | 18 | — | Yes | — |

\*Three F8 founder families produced exclusively fully fluorescent F9 broods
\*\* One F8 founder family produced exclusively fully fluorescent F10 broods

**Supplementary Table S3.** Nanopore sequencing and reference-genome coverage statistics for WolSEP. **(S3a)** Summary statistics for Nanopore whole-genome sequencing of WolSEP, including read number, total bases, read-length distribution, N50, and read quality. **(S3b)** Sequencing coverage of the three *Anopheles stephensi* chromosomes, the SEPARATOR construct (1184S4), and the *Wolbachia* wPip genome.

| **S3a. Nanopore sequencing summary** |  |  |  |
| **Metric** | **Value** |  |  |
|---|---|---|---|
| Number of reads | 1,795,140 |  |  |
| Total bases | 1,665,331,427 |  |  |
| Mean read length (bp) | 927.7 |  |  |
| Median read length (bp) | 367 |  |  |
| Read length N50 (bp) | 2,349 |  |  |
| SD of read length (bp) | 2,251.20 |  |  |
| Mean read quality | 17 |  |  |
| Median read quality | 21.7 |  |  |
| **S3b. sequencing coverage** |  |  |  |
| **ID** | **length** | **read_number** | **mean_coverage** |
| NC_050202.1 | 93706023 | 378622836 | 4.04 |
| NC_050203.1 | 88747589 | 355805536 | 4.01 |
| NC_050201.1 | 22713616 | 69895132 | 3.08 |
| 1184S4 | 8672 | 46495 | 5.36 |
| wPip | 1482455 | 436619637 | 294.52 |

**Supplementary Table S4.** RNA-seq characterization of WolSEP and LP1 mosquitoes. **(S4a)** RNA-seq libraries from male and female WolSEP and LP1 mosquitoes, with three biological replicates per sex and genotype. **(S4b)** Read-mapping statistics for each RNA-seq library. **(S4c)** Splice-junction read counts across the engineered SEPARATOR *dsx* cassette in WolSEP males and females. The exon 4–6 junction represents the predominant male-associated splice form, whereas exon 5-containing junctions represent female-associated splice forms. **(S4d)** Splice-junction read counts for endogenous *dsx* in WolSEP and LP1 males and females. **(S4e)** Differential expression of *groucho*(LOC118504642), the gene containing the SEPARATOR insertion, between WolSEP and LP1 mosquitoes. Adjusted *P* values were calculated using DESeq2 with Benjamini–Hochberg correction.

| **S4a. RNAseq libraries** |  |  |  |  |  |  |  |  |  |  |  |  |  |  |  |
| **Sample ID** | **Sample name** | **Label** | **Sex** | **Line** |  |  |  |  |  |  |  |  |  |  |  |
|---|---|---|---|---|---|---|---|---|---|---|---|---|---|---|---|
| 28478 | Wolbachia-SEPARATOR_male_Rep1 | X28478 | Male | WolSEP |  |  |  |  |  |  |  |  |  |  |  |
| 28479 | Wolbachia-SEPARATOR_male_Rep2 | X28479 | Male | WolSEP |  |  |  |  |  |  |  |  |  |  |  |
| 28480 | Wolbachia-SEPARATOR_male_Rep3 | X28480 | Male | WolSEP |  |  |  |  |  |  |  |  |  |  |  |
| 28481 | Wolbachia-SEPARATOR_female_Rep1 | X28481 | Female | WolSEP |  |  |  |  |  |  |  |  |  |  |  |
| 28482 | Wolbachia-SEPARATOR_female_Rep2 | X28482 | Female | WolSEP |  |  |  |  |  |  |  |  |  |  |  |
| 28483 | Wolbachia-SEPARATOR_female_Rep3 | X28483 | Female | WolSEP |  |  |  |  |  |  |  |  |  |  |  |
| 28484 | Wolbachia_male_Rep1 | X28484 | Male | LP1 |  |  |  |  |  |  |  |  |  |  |  |
| 28485 | Wolbachia_male_Rep2 | X28485 | Male | LP1 |  |  |  |  |  |  |  |  |  |  |  |
| 28486 | Wolbachia_male_Rep3 | X28486 | Male | LP1 |  |  |  |  |  |  |  |  |  |  |  |
| 28487 | Wolbachia_female_Rep1 | X28487 | Female | LP1 |  |  |  |  |  |  |  |  |  |  |  |
| 28488 | Wolbachia_female_Rep2 | X28488 | Female | LP1 |  |  |  |  |  |  |  |  |  |  |  |
| 28489 | Wolbachia_female_Rep3 | X28489 | Female | LP1 |  |  |  |  |  |  |  |  |  |  |  |
| **S4b. RNA-seq read mapping statistics** |  |  |  |  |  |  |  |  |  |  |  |  |  |  |  |
| **ID** | **Input_reads** | **Uniquely_mapped_reads** | **Uniquely_mapped_percent** | **Mapped_to_Multiple_Loci_reads** | **mapped_to_multiple_loci_percent** | **mapped_to_too_many_loci_reads** | **mapped_to_too_many_loci_percent** | **unmapped_too_many_mismatches_reads** | **unmapped_too_many_mismatches_percent** | **unmapped_too_short_reads** | **unmapped_too_short_percent** | **unmapped_other_reads** | **unmapped_other_percent** | **mapped_total_reads** | **mapped_total_percent** |
| 28478 | 23374255 | 20540896 | 87.88 | 1406352 | 6.02 | 81149 | 0.35 | 0 | 0 | 1314283 | 5.62 | 31575 | 0.14 | 22028397 | 94.25 |
| 28479 | 23284650 | 20719193 | 88.98 | 1406486 | 6.04 | 83459 | 0.36 | 0 | 0 | 1049865 | 4.51 | 25647 | 0.11 | 22209138 | 95.38 |
| 28480 | 22331578 | 19809139 | 88.7 | 1327408 | 5.94 | 80019 | 0.36 | 0 | 0 | 1088776 | 4.88 | 26236 | 0.12 | 21216566 | 95 |
| 28481 | 25914829 | 23279759 | 89.83 | 1231980 | 4.75 | 84558 | 0.33 | 0 | 0 | 1291319 | 4.98 | 27213 | 0.11 | 24596297 | 94.91 |
| 28482 | 21516048 | 19457644 | 90.43 | 1079745 | 5.02 | 75687 | 0.35 | 0 | 0 | 879538 | 4.09 | 23434 | 0.11 | 20613076 | 95.8 |
| 28483 | 21891553 | 19697043 | 89.98 | 1042177 | 4.76 | 73565 | 0.34 | 0 | 0 | 1053553 | 4.81 | 25215 | 0.12 | 20812785 | 95.08 |
| 28484 | 22496864 | 20021818 | 89 | 1357745 | 6.04 | 83531 | 0.37 | 0 | 0 | 1002315 | 4.46 | 31455 | 0.14 | 21463094 | 95.41 |
| 28485 | 21080513 | 18699959 | 88.71 | 1300122 | 6.17 | 74706 | 0.35 | 0 | 0 | 976780 | 4.63 | 28946 | 0.14 | 20074787 | 95.23 |
| 28486 | 23470757 | 20863110 | 88.89 | 1449612 | 6.18 | 81292 | 0.35 | 0 | 0 | 1046367 | 4.46 | 30376 | 0.13 | 22394014 | 95.42 |
| 28487 | 24282223 | 21724080 | 89.46 | 1229080 | 5.06 | 90651 | 0.37 | 0 | 0 | 1210296 | 4.98 | 28116 | 0.12 | 23043811 | 94.89 |
| 28488 | 24596279 | 22074013 | 89.75 | 1256842 | 5.11 | 89214 | 0.36 | 0 | 0 | 1150039 | 4.68 | 26171 | 0.11 | 23420069 | 95.22 |
| 28489 | 24235291 | 21740198 | 89.7 | 1184265 | 4.89 | 81608 | 0.34 | 0 | 0 | 1204247 | 4.97 | 24973 | 0.1 | 23006071 | 94.93 |
| **S4c. Splice-junction read counts for the SEPARATOR cassette** |  |  |  |  |  |  |  |  |  |  |  |  |  |  |  |
| **Line** | **Sample ID** | **Sex** | **Exon 4–5a (4425–4933)** | **Exon 4–5b (4425–5675)** | **Exon 4–6 (4425–6786)** | **Exon 5–6 (6625–6786)** | **Male-associated (%)** | **Female-associated (%)** | **Exon 4–5a : Exon 4–5b** |  |  |  |  |  |  |
| WolSEP | 28478 | male | 58 | 55 | 2585 | 486 | 84.17 | 15.83 | 1.05 |  |  |  |  |  |  |
| WolSEP | 28479 | male | 68 | 60 | 2157 | 496 | 81.30 | 18.70 | 1.13 |  |  |  |  |  |  |
| WolSEP | 28480 | male | 67 | 67 | 2085 | 449 | 82.28 | 17.72 | 1.00 |  |  |  |  |  |  |
| WolSEP | 28481 | female | 531 | 420 | 18 | 3414 | 0.52 | 99.48 | 1.26 |  |  |  |  |  |  |
| WolSEP | 28482 | female | 354 | 274 | 10 | 2213 | 0.45 | 99.55 | 1.29 |  |  |  |  |  |  |
| WolSEP | 28483 | female | 365 | 362 | 9 | 2978 | 0.30 | 99.70 | 1.01 |  |  |  |  |  |  |
| **S4d. Splice-junction read counts for endogenious *dsx*** |  |  |  |  |  |  |  |  |  |  |  |  |  |  |  |
| **Line** | **Sample ID** | **Sex** | **Exon 4–5a (4425–4933)** | **Exon 4–5b (4425–5675)** | **Exon 4–6 (4425–6786)** | **Exon 5–6 (6625–6786)** | **Male-associated (%)** | **Female-associated (%)** | **Exon 4–5a : Exon 4–5b** |  |  |  |  |  |  |
| WolSEP | 28478 | male | 0 | 0 | 39 | 0 | 100.00 | 0.00 | NA |  |  |  |  |  |  |
| WolSEP | 28479 | male | 0 | 1 | 37 | 0 | 100.00 | 0.00 | 0.00 |  |  |  |  |  |  |
| WolSEP | 28480 | male | 0 | 0 | 29 | 0 | 100.00 | 0.00 | NA |  |  |  |  |  |  |
| WolSEP | 28481 | female | 7 | 8 | 4 | 87 | 4.40 | 95.60 | 0.88 |  |  |  |  |  |  |
| WolSEP | 28482 | female | 2 | 7 | 8 | 67 | 10.67 | 89.33 | 0.29 |  |  |  |  |  |  |
| WolSEP | 28483 | female | 8 | 4 | 3 | 70 | 4.11 | 95.89 | 2.00 |  |  |  |  |  |  |
| LP1 | 28484 | male | 0 | 0 | 67 | 0 | 100.00 | 0.00 | NA |  |  |  |  |  |  |
| LP1 | 28485 | male | 0 | 0 | 46 | 1 | 97.87 | 2.13 | NA |  |  |  |  |  |  |
| LP1 | 28486 | male | 0 | 0 | 37 | 0 | 100.00 | 0.00 | NA |  |  |  |  |  |  |
| LP1 | 28487 | female | 7 | 6 | 6 | 96 | 5.88 | 94.12 | 1.17 |  |  |  |  |  |  |
| LP1 | 28488 | female | 2 | 4 | 12 | 76 | 13.64 | 86.36 | 0.50 |  |  |  |  |  |  |
| LP1 | 28489 | female | 5 | 12 | 9 | 101 | 8.18 | 91.82 | 0.42 |  |  |  |  |  |  |
| **S4e. Differential expression of the SEPARATOR insertion-site gene *groucho*** |  |  |  |  |  |  |  |  |  |  |  |  |  |  |  |
| **Comparison** | **Gene** | **baseMean** | **log2 fold change** | **95% CI (log<sub>2</sub> scale)** | **Adjusted P value** |  |  |  |  |  |  |  |  |  |  |
| WolSEP vs LP1, female | LOC118504642 (groucho) | 1029.31 | 0.144 | −0.039 to 0.327 | 0.299 |  |  |  |  |  |  |  |  |  |  |
| WolSEP vs LP1, male | LOC118504642 (groucho) | 1544.94 | 0.179 | 0.019 to 0.338 | 0.066 |  |  |  |  |  |  |  |  |  |  |

**Supplementary Table S5. Differential gene expression between WolSEP and LP1 males.** Genome-wide differential gene expression analysis comparing adult male WolSEP and LP1 *Anopheles stephensi* mosquitoes using DESeq2. Positive log₂ fold-change values indicate higher expression in WolSEP males, whereas negative values indicate lower expression relative to LP1 males. The table includes gene identifiers, NCBI gene annotations, expression estimates, log₂ fold changes, and statistical significance measures. Genes with Benjamini–Hochberg-adjusted *P* values < 0.05 were considered differentially expressed.

**Supplementary Table S6. Differential gene expression between WolSEP and LP1 females.** Genome-wide differential gene expression analysis comparing adult female WolSEP and LP1 *Anopheles stephensi* mosquitoes using DESeq2. Positive log₂ fold-change values indicate higher expression in WolSEP females, whereas negative values indicate lower expression relative to LP1 females. The table includes gene identifiers, NCBI gene annotations, expression estimates, log₂ fold changes, and statistical significance measures. Genes with Benjamini–Hochberg-adjusted *P* values < 0.05 were considered differentially expressed.

**Supplementary Table S7. Sex-biased differential gene expression in WolSEP mosquitoes.** Genome-wide differential gene expression analysis comparing adult male and female WolSEP *Anopheles stephensi* mosquitoes using DESeq2. Positive log₂ fold-change values indicate higher expression in males, whereas negative values indicate higher expression in females, assuming the male-versus-female contrast used in the Results. The table includes gene identifiers, NCBI gene annotations, expression estimates, log₂ fold changes, and statistical significance measures. Genes with Benjamini–Hochberg-adjusted *P* values < 0.05 were considered differentially expressed.

**Supplementary Table S8. Sex-biased differential gene expression in LP1 mosquitoes.** Genome-wide differential gene expression analysis comparing adult male and female LP1 *Anopheles stephensi* mosquitoes using DESeq2. Positive log₂ fold-change values indicate higher expression in males, whereas negative values indicate higher expression in females, assuming the male-versus-female contrast used in the Results. The table includes gene identifiers, NCBI gene annotations, expression estimates, log₂ fold changes, and statistical significance measures. Genes with Benjamini–Hochberg-adjusted *P* values < 0.05 were considered differentially expressed.

**Supplementary Table S9. Sex-by-genotype interaction analysis of gene expression in WolSEP and LP1 mosquitoes.** Genome-wide analysis of sex-dependent differences in gene expression between WolSEP and LP1 *Anopheles stephensi* mosquitoes. A DESeq2 interaction model was used to identify genes for which the expression difference between WolSEP and LP1 varied according to sex. Positive and negative interaction coefficients indicate opposite directions of the sex-dependent genotype effect, with their precise interpretation determined by the reference levels used in the statistical model. The table includes gene identifiers, NCBI gene annotations, interaction coefficients, and statistical significance measures. Genes with Benjamini–Hochberg-adjusted *P* values < 0.05 were considered to exhibit significant sex-by-genotype interactions.

**Supplementary Table S10. Gene Ontology enrichment analysis of genes upregulated in WolSEP males relative to LP1 males.** Gene Ontology (GO) enrichment analysis of genes exhibiting significantly higher expression in WolSEP males than in LP1 males. The analysis was performed using genes identified as differentially expressed by DESeq2 (adjusted *P* < 0.05). Enriched GO terms describe biological processes, molecular functions, and cellular components associated with the upregulated gene set. The table reports GO identifiers, term descriptions, and enrichment statistics. Nominal *P* values and multiple-testing-adjusted *P* values, where provided, should be distinguished when interpreting enrichment significance.

**Supplementary Table S11. Gene Ontology enrichment analysis of genes downregulated in WolSEP males relative to LP1 males.** Gene Ontology (GO) enrichment analysis of genes exhibiting significantly lower expression in WolSEP males than in LP1 males. The analysis was performed using genes identified as differentially expressed by DESeq2 (adjusted *P* < 0.05). Enriched GO terms describe biological processes, molecular functions, and cellular components associated with the downregulated gene set. The table reports GO identifiers, term descriptions, and enrichment statistics. Nominal *P* values and multiple-testing-adjusted *P* values, where provided, should be distinguished when interpreting enrichment significance.

**Supplementary Table S12. Gene Ontology enrichment analysis of genes upregulated in WolSEP females relative to LP1 females.** Gene Ontology (GO) enrichment analysis of genes exhibiting significantly higher expression in WolSEP females than in LP1 females. The analysis was performed using genes identified as differentially expressed by DESeq2 (adjusted *P* < 0.05). Enriched GO terms describe biological processes, molecular functions, and cellular components associated with the upregulated gene set. The table reports GO identifiers, term descriptions, and enrichment statistics. Nominal *P* values and multiple-testing-adjusted *P* values, where provided, should be distinguished when interpreting enrichment significance.

**Supplementary Table S13. Gene Ontology enrichment analysis of genes downregulated in WolSEP females relative to LP1 females.** Gene Ontology (GO) enrichment analysis of genes exhibiting significantly lower expression in WolSEP females than in LP1 females. The analysis was performed using genes identified as differentially expressed by DESeq2 (adjusted *P* < 0.05). Enriched GO terms describe biological processes, molecular functions, and cellular components associated with the downregulated gene set. The table reports GO identifiers, term descriptions, and enrichment statistics. Nominal *P* values and multiple-testing-adjusted *P* values, where provided, should be distinguished when interpreting enrichment significance.

**Supplementary Table S14. Gene Ontology enrichment analysis of genes with positive sex-by-genotype interaction coefficients.** Gene Ontology (GO) enrichment analysis of genes exhibiting significant positive sex-by-genotype interaction coefficients in the comparison between WolSEP and LP1 *Anopheles stephensi* mosquitoes. Genes were identified using a DESeq2 interaction model testing whether genotype-associated differences in expression depended on sex (adjusted *P* < 0.05). Positive interaction coefficients identify genes for which the sex-dependent genotype effect is positive under the model’s specified contrast. The table reports GO identifiers, term descriptions, and enrichment statistics. Nominal *P* values and multiple-testing-adjusted *P* values, where provided, should be distinguished when interpreting enrichment significance.

**Supplementary Table S15. Gene Ontology enrichment analysis of genes with negative sex-by-genotype interaction coefficients.** Gene Ontology (GO) enrichment analysis of genes exhibiting significant negative sex-by-genotype interaction coefficients in the comparison between WolSEP and LP1 *Anopheles stephensi* mosquitoes. Genes were identified using a DESeq2 interaction model testing whether genotype-associated differences in expression depended on sex (adjusted *P* < 0.05). Negative interaction coefficients identify genes for which the sex-dependent genotype effect is negative under the model’s specified contrast. The table reports GO identifiers, term descriptions, and enrichment statistics. Nominal *P* values and multiple-testing-adjusted *P* values, where provided, should be distinguished when interpreting enrichment significance.

**Supplementary Table S16.**
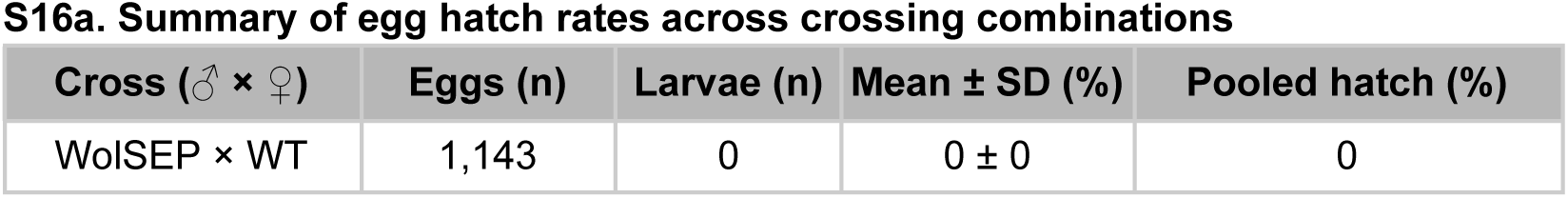
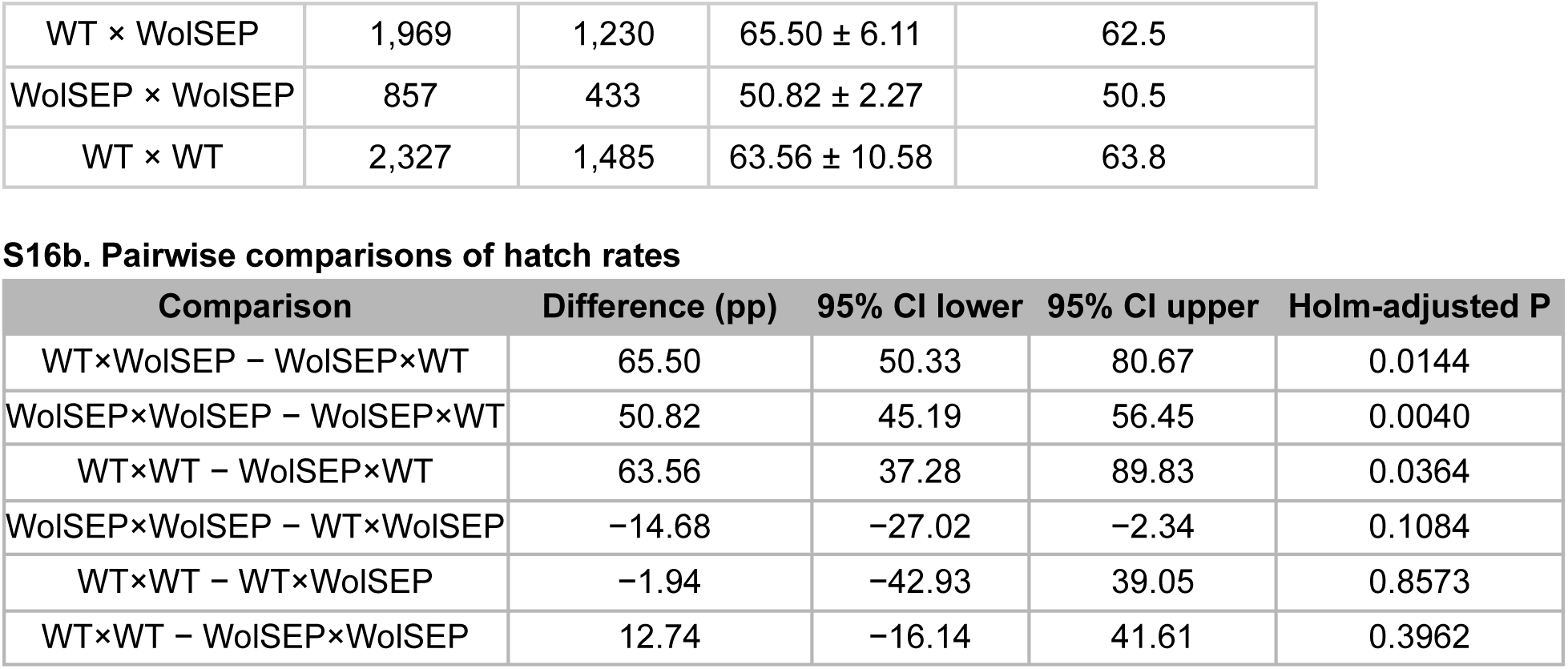
Cytoplasmic incompatibility induced by WolSEP. (**S16a**) Egg hatch rates in four crossing combinations involving WolSEP and wild-type (WT) mosquitoes across three biological replicates. Total egg and larval counts, mean hatch rates ± SD, pooled hatch rates. (**S16b**) Pairwise comparisons of hatch rates among crossing combinations using replicate-paired t-tests. Differences are expressed in percentage points, with unadjusted 95% confidence intervals and Holm-adjusted *P*-values.

| **Cross (♂ × ♀)** | **Eggs (n)** | **Larvae (n)** | **Mean ± SD (%)** | **Pooled hatch (%)** |
|---|---|---|---|---|
| WolSEP × WT | 1,143 | 0 | 0 ± 0 | 0 |
| WT × WolSEP | 1,969 | 1,230 | 65.50 ± 6.11 | 62.5 |
| WolSEP × WolSEP | 857 | 433 | 50.82 ± 2.27 | 50.5 |
| WT × WT | 2,327 | 1,485 | 63.56 ± 10.58 | 63.8 |
| **Comparison** | **Difference (pp)** | **95% CI lower** | **95% CI upper** | **Holm-adjusted P** |
| WT×WolSEP − WolSEP×WT | 65.50 | 50.33 | 80.67 | 0.0144 |
| WolSEP×WolSEP − WolSEP×WT | 50.82 | 45.19 | 56.45 | 0.0040 |
| WT×WT − WolSEP×WT | 63.56 | 37.28 | 89.83 | 0.0364 |
| WolSEP×WolSEP − WT×WolSEP | −14.68 | −27.02 | −2.34 | 0.1084 |
| WT×WT − WT×WolSEP | −1.94 | −42.93 | 39.05 | 0.8573 |
| WT×WT − WolSEP×WolSEP | 12.74 | −16.14 | 41.61 | 0.3962 |

**Supplementary Table S17.** Reproductive performance of WolSEP, LP1, and wild-type males crossed with wild-type females. **(S17a)** Egg production among ovipositing females, including the number of ovipositing females, observed mean egg counts ± SE, and quasi-Poisson GLM-estimated egg counts with 95% confidence intervals (CIs). (**S17b**) Pairwise comparisons of egg production, with egg-count ratios, 95% confidence intervals (CIs), Holm-adjusted *P*-values, and approximate minimum detectable effects (MDEs). (**S17c**) Oviposition rates of individually isolated wild-type females following exposure to WolSEP, LP1, or wild-type males, including the numbers of ovipositing and total females, mean oviposition rates ± SD across three biological replicates. Oviposition was used as an indirect indicator of reproductive performance. (**S17d**) Pairwise comparisons of oviposition rates, with estimated differences in percentage points (pp), 95% CIs, Holm-adjusted P-values, and approximate MDEs. Confidence intervals for pairwise comparisons are Bonferroni-adjusted. (**S17e**) Egg hatch in WolSEP male × WT female crosses performed as part of the male reproductive-performance assay, showing egg and larval counts and hatch rates for each biological replicate and pooled across replicates. MDEs were estimated at 80% power using a Bonferroni-adjusted significance threshold for three pairwise comparisons.

| **S17a. Egg production** |  |  |  |  |  |
| **Cross (♂ × ♀)** | **Females (n)** | **Mean eggs ± SE** |  |  |  |
|---|---|---|---|---|---|
| WolSEP × WT | 19 | 93.6 ± 6.8 |  |  |  |
| LP1 × WT | 16 | 118.0 ± 11.0 |  |  |  |
| WT × WT | 31 | 94.4 ± 6.7 |  |  |  |
| **S17b. Pairwise comparisons of egg production** |  |  |  |  |  |
| **Contrast** | **Egg-count ratio** | **95% CI lower** | **95% CI upper** | **Holm-adjusted P** | **MDE (ratio)** |
| WolSEP − LP1 | 0.792 | 0.589 | 1.06 | 0.1289 | 1.49 |
| WolSEP − WT | 0.993 | 0.757 | 1.30 | 0.9480 | 1.44 |
| LP1 − WT | 1.253 | 0.960 | 1.64 | 0.1289 | 1.44 |
| **S17c. Female oviposition following male exposure** |  |  |  |  |  |
| **Group** | **Females laying eggs / Total** | **Mean proportion ± SD** |  |  |  |
| WolSEP × WT | 19/60 | 0.32 ± 0.08 |  |  |  |
| LP1 × WT | 16/59 | 0.27 ± 0.04 |  |  |  |
| WT × WT | 31/64 | 0.48 ± 0.13 |  |  |  |
| **S17d. Pairwise comparisons of mating success among WolSEP, LP1, and wild-type male groups** |  |  |  |  |  |
| **Contrast** | **Estimate** | **95% CI lower** | **95% CI upper** | **Holm-adjusted P** | **MDE** |
| WolSEP − LP1 | 5.11 | −14.80 | 25.04 | 0.5396 | 26.94 |
| WolSEP − WT | −16.28 | −37.00 | 4.47 | 0.1206 | 28.05 |
| LP1 − WT | −21.39 | −41.70 | −1.13 | 0.0345 | 27.39 |
| **S17e. Egg hatch in crosses used for the WolSEP male reproductive-performance assay** |  |  |  |  |  |
| **Cross** | **Replicate** | **Eggs** | **Larvae** | **Hatch rate (%)** |  |
| WolSEP × WT | 1 | 690 | 9 | 1.3 |  |
| WolSEP × WT | 2 | 639 | 2 | 0.3 |  |
| WolSEP × WT | 3 | 449 | 0 | 0.0 |  |
| Total | — | 1778 | 11 | 0.6 |  |

**Supplementary Table S18.** Survival of WolSEP, SEPARATOR-only (AL1016), LP1, and wild-type males under virgin and mated conditions. **(S18a)** Benjamini–Hochberg (BH)-adjusted *P* values from pairwise log-rank tests comparing survival distributions among mosquito lines. **(S18b)** Median survival times and corresponding 95% confidence intervals for virgin and mated males of each line. *n* indicates the number of males included in each survival analysis.

| **S18a. BH-adjusted P values from pairwise log-rank tests** |  |  |  |  |  |  |
| **Comparison** | **Virgin males** | **Mated males** |  |  |  |  |
|---|---|---|---|---|---|---|
| WolSEP vs AL1016 | 1.0 × 10<sup>−9</sup> | 3.9 × 10<sup>−9</sup> |  |  |  |  |
| WolSEP vs LP1 | 2.4 × 10<sup>−7</sup> | 3.0 × 10<sup>−6</sup> |  |  |  |  |
| WolSEP vs WT | 1.3 × 10<sup>−7</sup> | 1.5 × 10<sup>−11</sup> |  |  |  |  |
| AL1016 vs LP1 | 0.6900 | 2.6 × 10<sup>−5</sup> |  |  |  |  |
| AL1016 vs WT | 0.3100 | 0.3112 |  |  |  |  |
| LP1 vs WT | 0.3100 | 0.0012 |  |  |  |  |
| **S18b. Median survival time** |  |  |  |  |  |  |
| **Line** | **n (Virgin)** | **Median (Virgin)** | **95% CI (Virgin)** | **n (Mated)** | **Median (Mated)** | **95% CI (Mated)** |
| WolSEP | 87 | 12 | 10–13 | 85 | 10 | 9–12 |
| AL1016 | 86 | 18 | 14–22 | 82 | 15 | 12–20 |
| LP1 | 87 | 16 | 14–18 | 90 | 14 | 13–15 |
| WT | 92 | 15 | 12–19 | 87 | 16 | 15–17 |

**Supplementary Table S19.** Statistical analysis of WolSEP male mating-competition assays. (**S19a**) Summary statistics for egg hatch when WolSEP males competed with wild-type (WT) males for WT females at WolSEP male:WT male:WT female ratios of 0:1:1, 1:1:1, 2:1:1, 5:1:1, and 10:1:1. Values include the number of biological replicates, total eggs and larvae, mean hatch rate ± SD, and Fried’s competitiveness index (C; mean ± SD). (**S19b**) Pairwise comparisons of egg hatch rates among competition treatments, with differences expressed in percentage points (pp), unadjusted 95% confidence intervals, and *P*-values adjusted using the Holm method across all 10 comparisons.

| **S19a. Summary statistics** |  |  |  |  |
| **Group** | **Total eggs** | **Total larvae** | **Hatch rate, mean ± SD (%)** | **Fried’s C, mean ± SD** |
|---|---|---|---|---|
| 0:1:1 | 3,228 | 2,007 | 65.6 ± 8.4 | — |
| 1:1:1 | 3,697 | 1,391 | 36.3 ± 8.7 | 0.85 ± 0.21 |
| 2:1:1 | 3,784 | 1,563 | 41.9 ± 3.7 | 0.29 ± 0.06 |
| 5:1:1 | 2,750 | 756 | 26.6 ± 10.8 | 0.37 ± 0.26 |
| 10:1:1 | 4,109 | 468 | 11.9 ± 5.2 | 0.59 ± 0.39 |
| **S19b. Pairwise comparisons** |  |  |  |  |
| **Comparison** | **Difference (pp)** | **95% CI lower** | **95% CI upper** | **Holm-adjusted P** |
| 0:1:1 vs 1:1:1 | 24.55 | 11.56 | 37.54 | 1.27E-03 |
| 0:1:1 vs 2:1:1 | 20.87 | 7.85 | 33.88 | 8.36E-03 |
| 0:1:1 vs 5:1:1 | 34.68 | 21.28 | 48.09 | 3.18E-06 |
| 0:1:1 vs 10:1:1 | 50.79 | 39.81 | 61.76 | 1.22E-18 |
| 1:1:1 vs 2:1:1 | -3.68 | -16.24 | 8.88 | 5.66E-01 |
| 1:1:1 vs 5:1:1 | 10.13 | -2.83 | 23.1 | 2.51E-01 |
| 1:1:1 vs 10:1:1 | 26.24 | 15.8 | 36.67 | 5.83E-06 |
| 2:1:1 vs 5:1:1 | 13.81 | 0.82 | 26.81 | 1.12E-01 |
| 2:1:1 vs 10:1:1 | 29.92 | 19.45 | 40.39 | 1.93E-07 |
| 5:1:1 vs 10:1:1 | 16.1 | 5.14 | 27.06 | 1.59E-02 |

**Supplementary Table S20.** Automated COPAS sorting and projected production capacity of first-instar WolSEP males. **(S20a)** Summary of COPAS sorting performance during gate establishment, an initial male-sorting test, and larger-scale sorting batches. GFP⁺DsRed⁺ larvae were classified as males and DsRed⁺-only larvae as females. Male recovery rate was calculated as the percentage of GFP⁺DsRed⁺ larvae identified during analysis that were recovered following sorting. Female contamination was determined by fluorescence microscopy of recovered larvae. Sorting time and average event rate are shown for each experiment. **(S20b)** Projected weekly WolSEP male-sorting capacity using one or multiple COPAS instruments operating in parallel. Projections were derived from Batches 1 and 2, in which 2,040 males were recovered in 7 min 24 s (4.59 males s⁻¹) and 1,865 males were recovered in 6 min 32 s (4.76 males s⁻¹), respectively, with no females detected among recovered larvae by fluorescence microscopy. The mean observed recovery rate (4.68 males s⁻¹ per instrument) was used to estimate weekly output at 50%, 75%, 90%, and 100% instrument utilization, with 100% corresponding to continuous operation for 168 h per week. Multi-instrument projections assume equivalent sorting performance and independent parallel operation. Projected values represent theoretical sorting capacities and do not account for limitations in upstream mosquito production, sample preparation and loading, instrument maintenance, downstream handling, or quality-control procedures.

| **Experiment** | **Total events** | **Larvae analyzed** | **GFP+DsRed** | **DsRed-only** | **Unclassified larvae** | **GFP+DsRed males collected** | **GFP+DsRed recovery rate (%)** | **DsRed-only larvae detected by microscopy (%)** | **Sorting time** | **Recovered males/minute** | **Average event rate (events s<sup>-1</sup>)** | **Recovered males/second** |
|---|---|---|---|---|---|---|---|---|---|---|---|---|
| **Gate setup** | 2,417 | 1,937 | 951 | 980 | 6 | — | — | — | — | — | — | — |
| **Male sorting test** | 2,252 | 1,778 | 900 | 875 | 3 | 613 | 68.1 | 0 | 16 min 32 s | 37.1 | 2.3 | 0.62 |
| **Batch 1** | 6,873 | 5,214 | 2,830 | 2,205 | 179 | 2,040 | 72.1 | 0 | 7 min 24 s | 275.7 | 15.5 | 4.59 |
| **Batch 2** | 7,405 | 5,905 | 3,139 | 2,672 | 94 | 1,865 | 59.4 | 0 | 6 min 32 s | 285.5 | 18.9 | 4.76 |
| **Scenario** | **Utilization** | **Operating time per COPAS (h/week)** | **Recovered males/s/COPAS** | **1 COPAS males/week** | **2 COPAS males/week** | **4 COPAS males/week** | **8 COPAS males/week** | **10 COPAS males/week** |  |  |  |  |
| **Observed Batch 1 rate** | 100% | 168 | 4.59 | 2.78 M | 5.56 M | 11.12 M | 22.23 M | 27.79 M |  |  |  |  |
| **Observed Batch 2 rate** | 100% | 168 | 4.76 | 2.88 M | 5.75 M | 11.51 M | 23.02 M | 28.77 M |  |  |  |  |
| **Mean observed rate** | 100% | 168 | 4.68 | 2.83 M | 5.66 M | 11.31 M | 22.62 M | 28.28 M |  |  |  |  |
| **Mean rate, conservative operation** | 50% | 84 | 4.68 | 1.41 M | 2.83 M | 5.66 M | 11.31 M | 14.14 M |  |  |  |  |
| **Mean rate, moderate operation** | 75% | 126 | 4.68 | 2.12 M | 4.24 M | 8.48 M | 16.97 M | 21.21 M |  |  |  |  |
| **Mean rate, high operation** | 90% | 151.2 | 4.68 | 2.55 M | 5.09 M | 10.18 M | 20.36 M | 25.45 M |  |  |  |  |
| **Mean rate, continuous operation** | 100% | 168 | 4.68 | 2.83 M | 5.66 M | 11.31 M | 22.62 M | 28.28 M |  |  |  |  |

**Supplementary Table S21.**
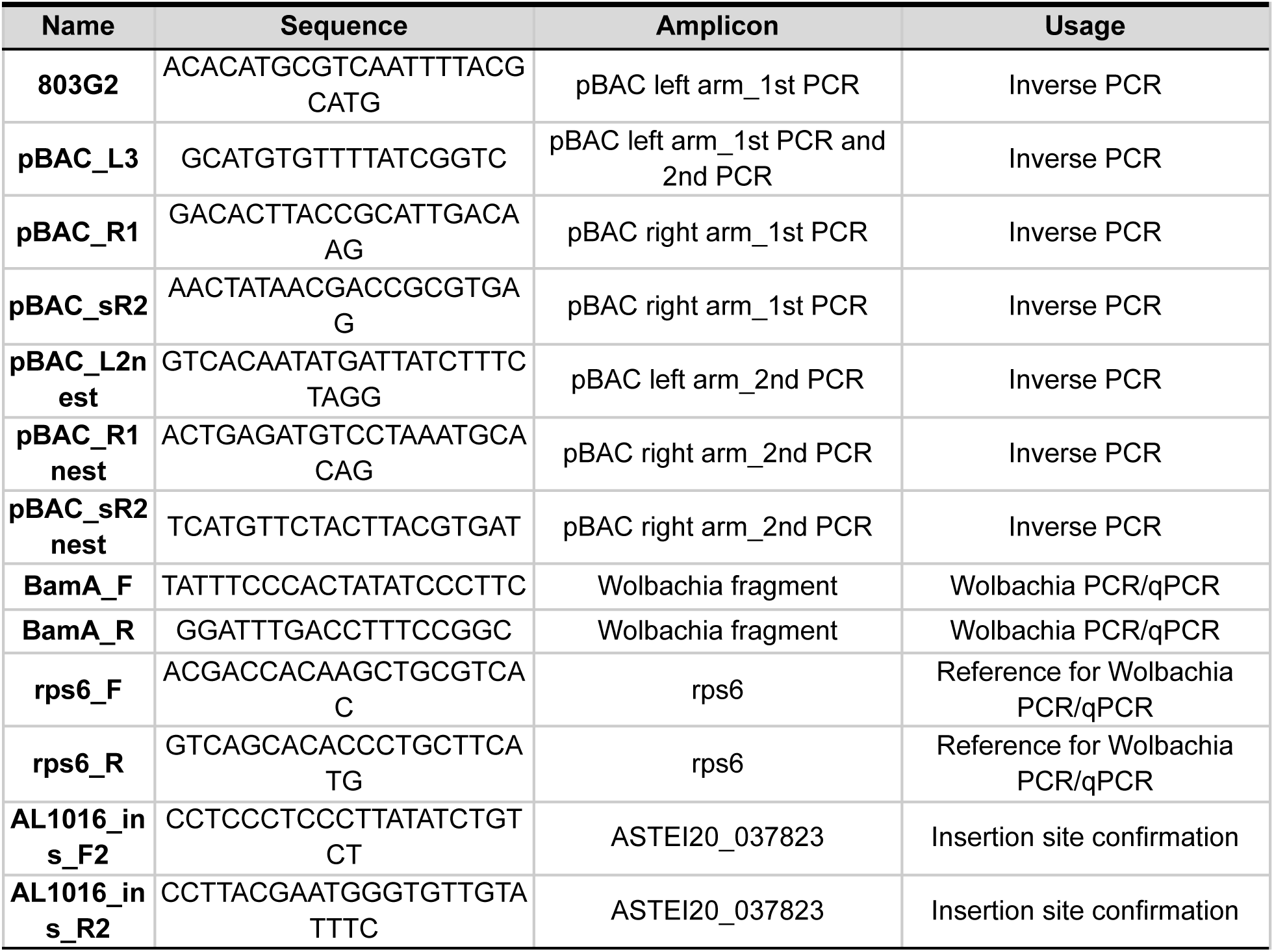
Primers used for molecular characterization of the SEPARATOR insertion and detection and quantification of *Wolbachia*. Primer names, nucleotide sequences, amplification targets, and experimental applications are shown. Primers targeting the piggyBac transgene boundaries and genomic insertion locus were used for inverse PCR and insertion-site confirmation. *Wolbachia* BamA primers were used for PCR/qPCR detection and quantification, with *An. stephensi rps6* used as the host reference.

## Supplementary Results

### Genome-wide transcriptional comparisons between WolSEP and LP1

Genome-wide differential expression analysis identified substantial transcriptional differences between WolSEP and LP1. In males, 4,855 genes were differentially expressed at an adjusted *P* < 0.05, including 2,221 upregulated and 2,634 downregulated genes in WolSEP relative to LP1 (Fig. S5A, Table S5). In females, 2,797 genes were differentially expressed, including 1,345 upregulated and 1,452 downregulated genes (Fig. S5B, Table S6).

To characterize sex-dependent transcription, we compared male and female expression within each line. In WolSEP, 6,945 genes showed sex-biased expression, including 3,531 with higher expression in males and 3,414 with higher expression in females (Fig. S5C, Table S7). In LP1, 7,733 genes showed sex-biased expression, including 3,928 with higher expression in males and 3,805 with higher expression in females (Fig. S5D, Table S8). We next tested whether the expression difference between WolSEP and LP1 depended on sex. This analysis identified 2,132 genes with significant sex × genotype interactions at an adjusted *P* < 0.05, comprising 1,236 with positive and 896 with negative interaction coefficients (Table S9).

GO enrichment analyses were performed separately for genes differentially expressed between WolSEP and LP1 within each sex, between males and females within each line, and for genes with significant sex × genotype interactions (Tables S10–S15). Among reproduction-related GO terms, spermatogenesis showed nominal enrichment among genes upregulated in WolSEP relative to LP1 in males (*P* = 0.01419). Broader developmental terms also showed nominal enrichment, including regulation of cell differentiation in the male and female downregulated sets (*P* = 0.01069 and 0.01567, respectively), system development in the female upregulated set (*P* = 0.04374), and multicellular organism development and neuron development among genes with negative interaction coefficients (*P* = 0.00463 and 0.00521, respectively). Neither interaction gene set showed nominal enrichment for the reported reproduction, sexual reproduction, or gamete-generation terms. The interaction-associated enrichments primarily involved translation, RNA processing, and signaling, although these findings do not exclude effects on sexual development or reproduction.

Because WolSEP and LP1 differ in genetic background as well as the presence of the SEPARATOR transgene, the observed differential expression patterns, sex × genotype interactions, and associated GO enrichments cannot be attributed specifically to SEPARATOR integration.

